# BRIDGE: an open-source framework for processing trabecular bone micro-CT scans, strain data and quantum data encoding

**DOI:** 10.64898/2026.12.16.774478

**Authors:** Isabella Florez, Ahmed Farhat, James Le Houx, Edoardo Altamura, Gianluca Tozzi

## Abstract

Trabecular bone mechanics are studied with micro-computed tomography (micro-CT), micro-finite-element (micro-FE) models and digital volume correlation (DVC), but these steps sit in separate tools, and methods that measure deformation from images lack an exact reference. Here we present BRIDGE (Bone Reconstruction, Image Deformation, Generation and Encoding), an open-source Python library with a browser interface that links morphometrics, synthetic bone, micro-FE, DVC and the reduction of volumes to a few features encoded in quantum states, as current quantum computers can load only a few numbers per sample. It generates bone matched to a scan, deforms it by a known field and checks every module against a known answer. Trabecular thickness, separation and connectivity agree with BoneJ to within 0.5%, and an anisotropic, perforated generator came closest to porcine vertebral bone of eleven generators. The DVC was at least as precise as the open code spam on repeated scans, and agreed with published displacements of five loaded vertebrae to within 2 µm. The whole pipeline runs in about four minutes on a laptop. BRIDGE gives image-correlation methods a ground truth for bone, and gives quantum machine learning a documented route from scan to encoded data.

## Introduction

Trabecular bone is the porous bone found inside the vertebrae and at the ends of long bones. It is a network of thin plates and rods, called trabeculae, that carries and transfers much of the load on these bones (Keaveny et al., 2001). When this network weakens, as in osteoporosis, bones can break under everyday loads. These fragility fractures occur most often in the spine, hip and wrist and are a large and growing burden in ageing populations (Borgström et al., 2020; Kanis et al., 2021). Bone mineral density, the usual clinical measure, shows how much mineral is present but not how it is arranged, and patients with similar density can have very different architectures (Tamimi et al., 2020). Architecture is described by bone volume fraction (BV/TV), by trabecular thickness (Tb.Th) and separation (Tb.Sp), which measure the bone and the marrow spaces of the same structure, by trabecular number (Tb.N) (Bouxsein et al., 2010), and by fabric, the preferred orientation of the trabeculae, usually measured by the mean intercept length and summarised as the degree of anisotropy (DA) (Harrigan and Mann, 1984; Moreno, Borga and Smedby, 2014). Volume fraction and fabric together explain most of the variance of the elastic constants of trabecular bone (Zysset, 2003; Gross, Pahr and Zysset, 2013; Musy et al., 2017).

Micro-computed tomography (micro-CT) images this architecture in three dimensions (Bouxsein et al., 2010). Micro-finite-element (micro-FE) models divide the bone in these images into small elements and calculate how it deforms under load, which gives its stiffness and the strain in each trabecula (van Rietbergen et al., 1995; van Rietbergen and Ito, 2015). Digital volume correlation (DVC) compares scans of the same specimen under different loads and measures the displacement and strain inside it (Tozzi and Dall’Ara, 2025). Subject-specific micro-FE models are now validated against DVC, from the mouse tibia (Oliviero, Giorgi and Dall’Ara, 2018) to porcine vertebrae (Costa et al., 2017; Palanca, Oliviero and Dall’Ara, 2022). For human vertebrae, micro-FE displacements have been compared with DVC of tomosynthesis images in one specimen (Oravec et al., 2019), and homogenised models with DVC of micro-CT (Garavelli et al., 2025). These analyses are usually carried out in separate software (Table 1). BoneJ provides trabecular morphometry (Doube et al., 2010; Domander, Felder and Doube, 2021); spam provides registration, DVC and correlated random fields (Stamati et al., 2020); PoreSpy generates and analyses porous media (Gostick et al., 2019) and scikit-fem assembles finite-element models (Gustafsson and McBain, 2020); and commercial packages such as Avizo and DaVis StrainMaster offer image processing and DVC (Thermo Fisher Scientific, 2026a; LaVision GmbH, 2026), with uses from the analysis of pore networks (Zhang, Su and Song, 2025) to the measurement of internal strain (Poppe et al., 2019). None of the packages considered here combines bone morphometry, calibrated synthetic bone, micro-FE, DVC, comparison of simulated and measured fields and reduced export for machine learning in one open workflow. Moving data between programs with different formats, conventions and units makes complete analyses hard to reproduce, verify or teach. The size of the images adds to the difficulty: a single micro-CT image of rock has reached 41 billion voxels (Maes, Pringle and Menke, 2026). Validation is a related problem. In a real experiment the displacement inside the specimen is unknown, so DVC errors are estimated from unloaded repeated scans or from images given a simple known transformation (Tozzi and Dall’Ara, 2025; Holmes et al., 2023), and community benchmarks provide shared data (Tong et al., 2026) but not a workflow in which the microstructure, its mechanical response and the reference field are all controlled.

**Table 1.** Capabilities of existing software packages for parts of the workflow: a secondary evaluation from published papers and developer documentation, not from running the software (see the footnote for the meaning of each entry)

| **Software** | **Bone morpho-metrics** | **Synthetic struc-tures** | **Micro-FE** | **DVC** | **Field compar-ison** | **Reduced, en-coded export** | **Browser use** | **Open source** | **Auto-mated tests** |
|---|---|---|---|---|---|---|---|---|---|
| BoneJ / BoneJ2 | Yes | – | – | – | – | – | – | Yes | Yes |
| spam | Partial<sup>a</sup> | Partial<sup>b</sup> | Partial<sup>c</sup> | Yes | Partial<sup>d</sup> | – | – | Yes | Yes |
| Avizo† | Partial<sup>h</sup> | – | Partial<sup>c</sup> | Partial<sup>e</sup> | Partial<sup>i</sup> | – | – | – | n/a |
| DaVis StrainMaster† | – | – | – | Yes | Partial<sup>j</sup> | – | – | – | n/a |
| PoreSpy | Partial<sup>f</sup> | Yes | – | – | – | – | – | Yes | Yes |
| scikit-fem | – | – | Partial<sup>g</sup> | – | – | – | – | Yes | Yes |

*Secondary evaluation: all entries are taken from the cited papers and developer documentation, not from tests by the authors. † Licensed commercial software that the authors did not run; its capabilities are as described in the developers’ documentation (Thermo Fisher Scientific, 2026a,b,c; LaVision GmbH, 2026). Yes: provided directly. Partial: provided in a general or non-bone-specific form, or only with user code. –: not provided. n/a: not publicly documented. <sup>a</sup> Geometric measures of granular and porous materials rather than bone morphometrics. <sup>b</sup> Correlated random fields, not calibrated to bone. <sup>c</sup> Meshing for FE analysis without a micro-FE solver for bone (in Avizo, the XWind extension, with export to external solvers and of DVC displacements at the mesh boundaries). <sup>d</sup> Strain fields from DVC, without comparison with simulated fields. <sup>e</sup> Optional DVC extension (Avizo XDigitalVolumeCorrelation). <sup>f</sup> Porosity, local thickness and other porous-media metrics. <sup>g</sup> General FE assembly; image-based meshing and boundary conditions are left to the user. <sup>h</sup> General three-dimensional quantification; trabecular bone analysis can be automated as a user recipe, but the pages cited do not list the standard bone measures. <sup>i</sup> General registration and arithmetic between volumes; the pages cited do not describe a comparison of simulated and measured fields. <sup>j</sup> DVC in the DaVis software, with data export in FE formats (ABAQUS input files); the brochure cited does not describe a comparison with simulated fields. Sources: BoneJ and BoneJ2, Doube et al. (2010) and Domander, Felder and Doube (2021); spam, Stamati et al. (2020); Avizo, Thermo Fisher Scientific (2026a,b,c); DaVis StrainMaster, LaVision GmbH (2026); PoreSpy, Gostick et al. (2019); scikit-fem, Gustafsson and McBain (2020).*

Synthetic microstructures can supply such controlled references, because their architecture is known exactly. Level cuts of Gaussian random fields have long modelled porous materials (Teubner, 1991; Torquato, 2002; Gostick et al., 2019), and anisotropic fields have been used to reconstruct cancellous bone (He et al., 2024). Spinodoid, Voronoi and triply periodic minimal-surface (TPMS) structures (Kumar et al., 2020; Gómez et al., 2016; Al-Ketan and Abu Al-Rub, 2019; Elenskaya, Tashkinov and Silberschmidt, 2025) and rule-based models (Grande-Barreto et al., 2023) form other families, and open software such as morphoGen now gathers models, measures and solvers for virtual microstructures in one package (Dirrenberger, 2026). When matched to trabecular bone on volume fraction, gyroid and spinodoid structures differed from it in many other measures and were less stiff, whereas a Voronoi-like lattice came closer (Vafaeefar et al., 2023). Generative networks and diffusion models learn structure from images instead (Mosser, Dubrule and Blunt, 2017; Lyu and Ren, 2024; Angermann et al., 2024), but they reproduce the statistics of their training images and need large training sets. Neural cellular automata learn a steerable growth rule from a single template and have reproduced trabecular bone in two dimensions (Xiang and Wang, 2027). To serve as a reference, a synthetic structure for bone should reproduce measured morphometrics, be judged on measures not used to calibrate it, and support mechanical simulation. When the structure is loaded in a micro-FE model, the calculated displacement is not uniform, because some trabeculae deform more than others. The image can then be warped by this displacement, so that the true displacement is known at every voxel. Running DVC on the original and the warped image gives the error of the measurement for a realistic deformation, rather than for the rigid shifts and uniform strains usually imposed (Dall’Ara and Tozzi, 2022). This has been done for the human femur by deforming the undeformed scan itself (Henyš, Dall’Ara and Martelli, 2025). Deforming a repeated scan instead, as we do here, also includes the noise of a second acquisition, a step recommended by Tozzi and Dall’Ara (2025).

A further motivation is quantum machine learning (QML), which uses quantum computers to find patterns in data (Biamonte et al., 2017; Havlíček et al., 2019; Schuld and Killoran, 2019). Classical data must first be loaded into quantum states, and this input problem can dominate the cost of a whole algorithm (Biamonte et al., 2017). Current noisy devices (Preskill, 2018) can load only a few numbers per sample, whereas a pixel-by-pixel encoding such as the novel enhanced quantum representation (NEQR; Zhang et al., 2013), extended to three dimensions, needs 3*n* qubits for the voxel positions of a volume of side 2*^n^* (He et al., 2025), or 30 for a single 1024^3^ micro-CT sub-volume, and a very deep circuit. Volumes must therefore be reduced to a few features before encoding, and the reduction becomes part of the model. Principal component analysis (PCA) has been used for this before quantum kernel learning (Huang et al., 2021; Chen et al., 2025), and the reduction shapes the kernel, whose matrix approaches the identity when encoded states spread over a large state space (Huang et al., 2021; Thanasilp et al., 2024). In earlier work, which classified synthetic trabecular bone by BV/TV from texture features of micro-CT slices, the quantum kernel trailed a classical support vector machine by 0.090–0.116 in accuracy with linear reductions. After PCA and random projection its kernel matrix was nearly diagonal, which leaves little similarity between samples to learn from. With uniform manifold approximation and projection (UMAP), which preserves the neighbourhood structure of the data, the quantum and classical accuracies did not differ significantly (Florez et al., 2026). The same feature map thus performed differently depending on how the features were reduced, so the translation of images into the quantum domain is the step that needs control.

Here we present BRIDGE (Bone Reconstruction, Image Deformation, Generation and Encoding), an open Python library and browser application developed to address three gaps: the analysis of trabecular bone is split across separate tools, measurements of internal deformation have no exact reference, and quantum models need small, reproducible representations of large volumes. BRIDGE links micro-CT morphometrics, a synthetic-bone generator calibrated to measured BV/TV and Tb.Th, voxel and tetrahedral micro-FE, DVC, the comparison of simulated and measured fields, and a quantum bridge that reduces volumes or strain maps and encodes them in quantum states. None of these components is new on its own: the morphometrics follow BoneJ, the micro-FE and DVC follow established formulations, and the reductions are standard. The contribution is to join them in one tested workflow and to check each step against a known answer or an independent reference: exact solutions, BoneJ, published generators, repeated scans, the open DVC code spam and loaded porcine vertebrae.

## Results

### One workflow from scan to encoded data

Fig. 1a outlines the workflow. A micro-CT scan is segmented and measured; its BV/TV and Tb.Th calibrate a synthetic volume; micro-FE on the real or the synthetic bone gives its stiffness and its displacement and strain fields; DVC measures displacement and strain between two scans, or between a scan and a copy warped by a known field, which gives the error of the measurement; simulated and measured fields are compared on a common grid; and volumes or fields are reduced and encoded for quantum models. Every calculation sits in one library, shared by the browser application, the command-line scripts and 273 automated tests, and every result is exported with a manifest of voxel size, axis order and software version (Methods). Fig. 1b–e summarise the results presented below.

**Fig. 1.**
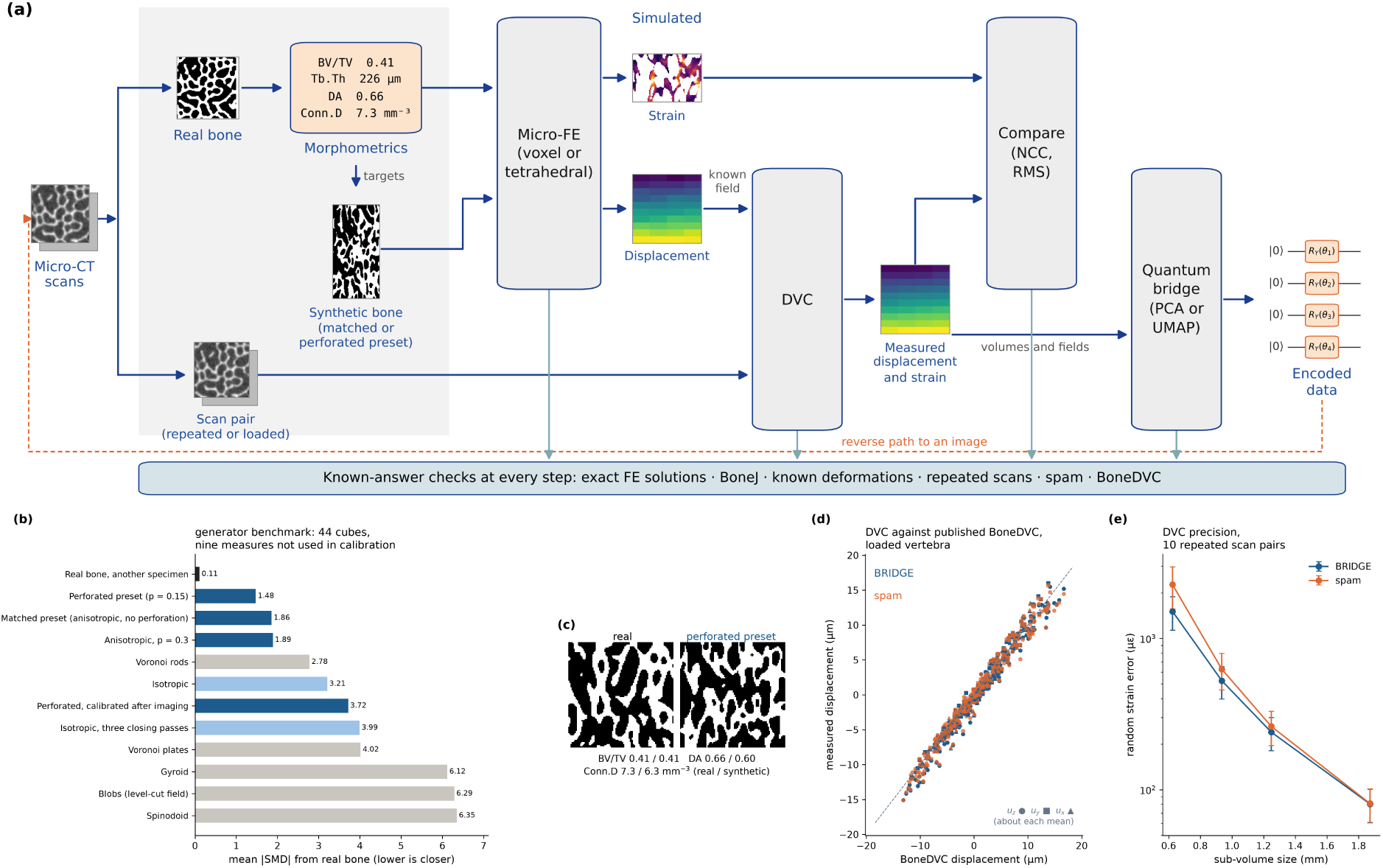
BRIDGE at a glance. (a) The BRIDGE workflow. A micro-CT scan is segmented and measured; its morphometrics calibrate a synthetic structure; micro-FE on real or synthetic bone gives the stiffness and the displacement and strain fields; DVC measures displacement and strain between two real scans, or between a scan and a copy deformed by a known field such as the micro-FE displacement, which gives the error of the measurement; simulated and measured fields are compared; and volumes or displacement and strain maps are reduced and encoded in quantum states. Every step is checked against a known answer (bottom), and the reduction can be reversed from reduced data to an image. (b) Mean absolute standardised difference (|SMD|) from real bone over nine measures not used in calibration (44 cubes, 39 µm), for the versions of the generator of this work (dark blue, anisotropic; light blue, isotropic) and the published generator families (grey); the black bar is the difference when each real cube is paired with the most similar cube from another specimen. (c) Longitudinal slices of a real bone cube and of a synthetic cube matched to it (perforated preset), with the mean bone volume fraction (BV/TV), degree of anisotropy (DA) and connectivity density (Conn.D) of the real cubes and of the preset. (d) Displacements measured in an intact porcine vertebra under 6,500 N by BRIDGE (blue) and by the local DVC of spam (orange; used on the same vertebrae to develop data-driven image mechanics, Soar et al., 2024), against the displacements published for the same scans with BoneDVC, the global DVC of Palanca, Oliviero and Dall’Ara (2022), each component about its mean. (e) Random strain error on repeated, unloaded scans of bone against sub-volume size, for BRIDGE and spam on the same images (ten pairs; mean ± SD).

Both micro-FE solvers reproduced exact solutions (Supplementary Table S2). A solid block in compression returned the material modulus exactly with the voxel solver, a column of two materials behaved as springs in series within 1.4%, and torsion returned the shear modulus within 3%; the tetrahedral solver, with clamped ends, was 1.9% stiffer, as the end constraint predicts. Binning masks twofold before meshing, as in the benchmark and the case studies, made the axial modulus about 11% too high for real bone and 18–19% too high for synthetic bone, but did not change the ranking of the generators (Supplementary Fig. S3; Supplementary Note 1).

### Morphometrics reproduce BoneJ

BRIDGE re-implements the morphometrics of BoneJ (Methods). On 14 binary masks at 39 µm (ten real vertebral cubes segmented as in Fig. 2a–e, two matched synthetic cubes and two phantoms of known geometry), BV/TV and connectivity density (Conn.D) were identical to BoneJ 7.2.2. On the real cubes, Tb.Th differed from BoneJ by −0.2 ± 0.2% (mean ± SD; *r* = 0.999) and Tb.Sp by +0.5 ± 0.1% (*r* = 1.000), and both were exact on the phantoms (Fig. 2f–j; Supplementary Table S4). DA was 0.025 ± 0.006 higher (*r* = 0.998), a nearly constant offset that does not change the ranking of samples. Matching the definitions alone was not enough. An earlier version of BRIDGE, with the same definitions but simpler algorithms, gave Tb.Th 7.9% and Tb.Sp 5.3% below BoneJ, DA 24% below and Conn.D 5.5 ± 5.1% above, until the local thickness, the line casting for anisotropy and the face correction of the Euler characteristic were aligned with BoneJ. The direct Tb.N, 1*/*(Tb.Th + Tb.Sp), agreed with an explicit measurement of the spacing of the mid-axes to within 2% (*r* = 0.98), whereas the plate-model value BV/TV / Tb.Th was 19% higher. Thresholding whole scans rather than single cubes left group means unchanged but moved single cubes by up to 0.08 in BV/TV and 15% in Tb.Th (Supplementary Note 2).

**Fig. 2.**
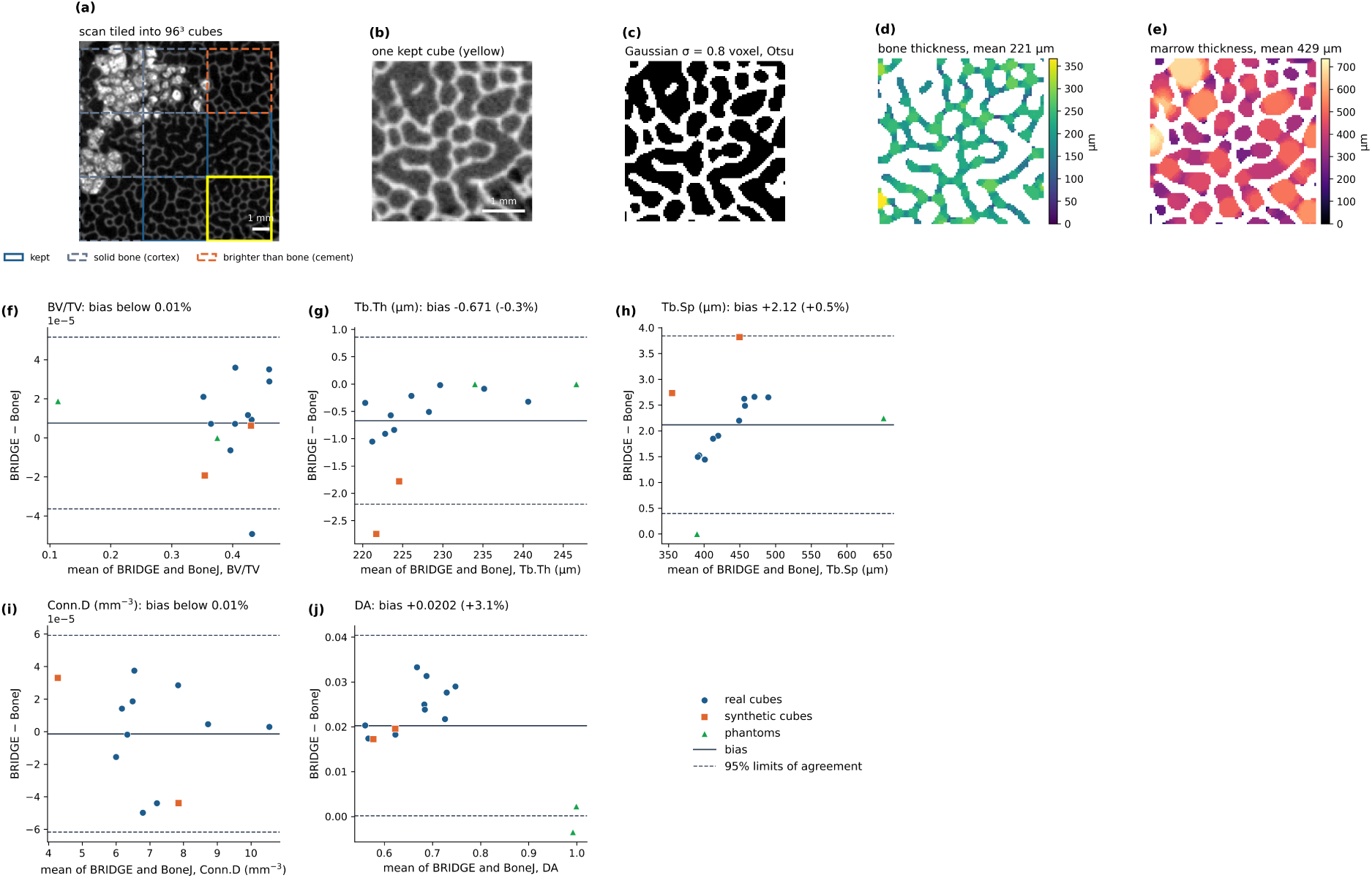
Morphometrics, from scan to agreement with BoneJ. (a) Axial slice of a vertebral scan (Specimen 1, volume of interest VOI1, 39 µm) tiled into cubes of 96^3^ voxels: cubes of trabecular bone are kept (blue); cubes containing solid bone (cortex or a filled region, grey) or material brighter than bone (cement, orange) are rejected. (b) One kept cube; (c) the same cube after Gaussian smoothing (*σ* = 0.8 voxel) and Otsu’s threshold; (d) local thickness of the bone and (e) of the marrow, whose means are Tb.Th and Tb.Sp of the cube. Scale bars 1 mm. (f–j) Agreement of BRIDGE with BoneJ on the same 14 masks (Bland–Altman plots: difference against mean, with the bias (solid line) and the 95% limits of agreement (dashed); real cubes, synthetic cubes and phantoms marked separately): (f) BV/TV, (g) Tb.Th, (h) Tb.Sp, (i) Conn.D and (j) DA.

### Calibrated synthetic bone comes closest to real bone

The generator places bone at the zero-crossings of a warped Gaussian random field, stretched along the loading axis by a ratio *a* and optionally perforated by a second field (Fig. 3a–f; Methods). Calibration matched BV/TV within 0.007 and Tb.Th within 10 µm in one to four steps, over a range that covers both porcine vertebral and human trabecular bone (Supplementary Note 3). The two controls act on different properties (Fig. 3g). At the mean BV/TV and Tb.Th of the real vertebral cubes, raising *a* from 1 to 3 raised DA from 0.05 to 0.79 and the ratio of axial to transverse stiffness from 1.05 to 2.9, with little change in connectivity, whereas raising the perforation *p* from 0 to 0.3 raised Conn.D by 1.9–2.3 mm^−3^ and lowered the axial modulus by 11–13%. Real bone (DA 0.66, stiffness ratio 1.93) lies close to *a* = 2, but no setting reached its connectivity density of 7.3 mm^−3^.

**Fig. 3.**
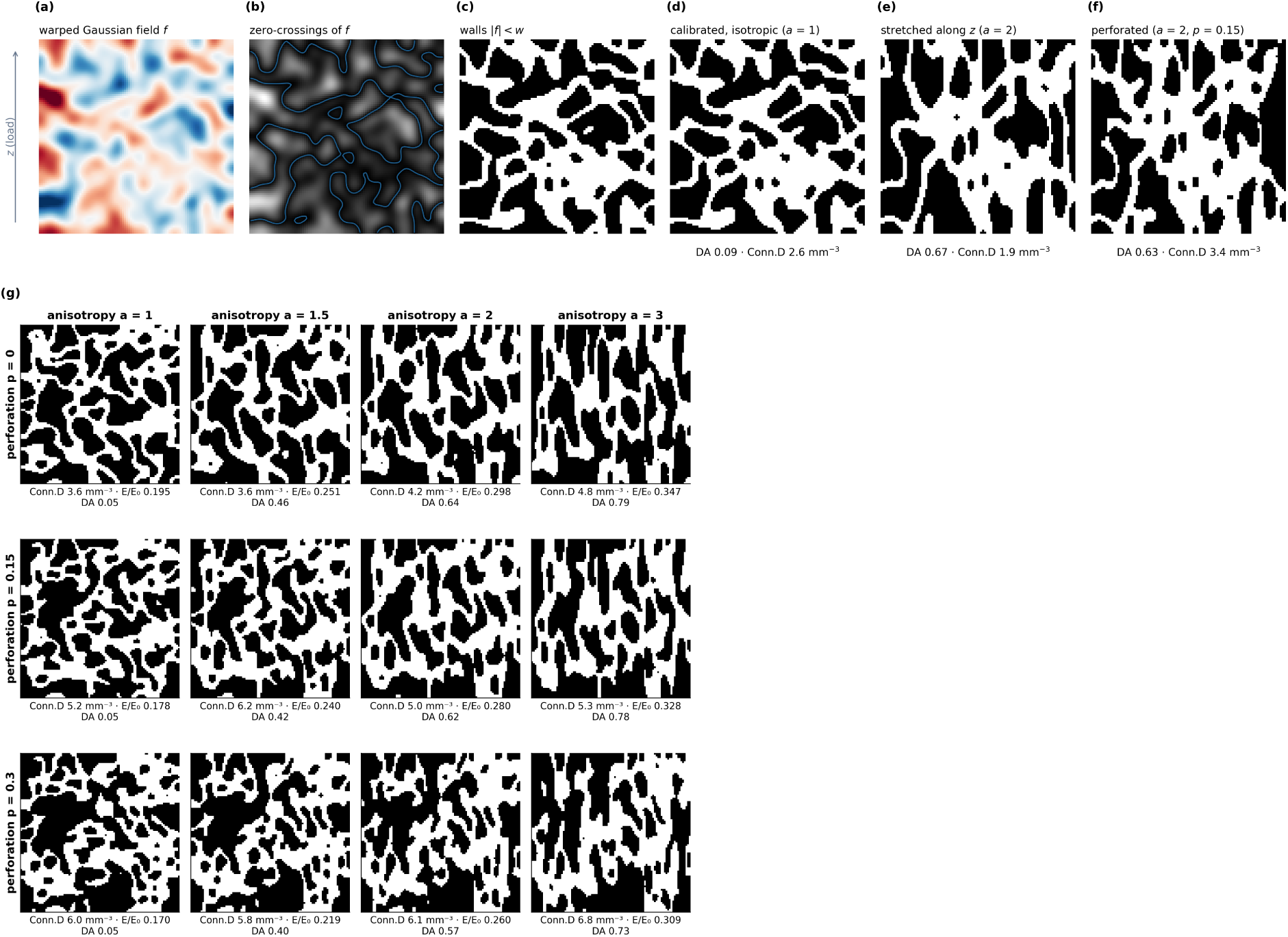
The generator and its two controls (96^3^ voxels at 39 µm; longitudinal slices, loading axis vertical). (a) Warped Gaussian random field *f*; (b) its zero-crossings; (c) walls where |*f*| *< w*, with *w* set by the target BV/TV; (d) the calibrated volume, matched to BV/TV 0.41 and Tb.Th 226 µm; (e) the same field stretched twofold along the loading axis (*a* = 2); (f) the stretched field with perforation *p* = 0.15. Beneath (d)–(f): degree of anisotropy (DA) and connectivity density (Conn.D). (g) Effect of the anisotropy ratio *a* and perforation *p* at the mean BV/TV (0.41) and Tb.Th of the real cubes (two seeds per cell); beneath each slice: Conn.D, axial apparent modulus relative to the tissue modulus (micro-FE on the mask binned twofold) and DA, as means over the two seeds. For comparison, the real cubes have Conn.D 7.3 mm^−3^, axial modulus 0.317 of the tissue modulus and DA 0.66 (means).

Six versions of the generator and re-implementations of five published families were matched on BV/TV and Tb.Th to 44 cubes of porcine vertebral bone and judged on nine measures not used for matching, including micro-FE stiffness, by their mean absolute standardised difference (|SMD|) from real bone (Methods). The perforated preset (*a* = 2, *p* = 0.15) came closest (mean |SMD| 1.48; Fig. 4), followed by the matched preset, which is anisotropic but not perforated (1.86), perforation 0.3 (1.89) and Voronoi rods (2.78). Voronoi plates scored 4.0 and the gyroid, blobs and spinodoid 6.1–6.4, against 0.11 when each real cube was paired with the most similar cube from another specimen (Supplementary Figs. S5–S7; Supplementary Table S5). Anisotropy was the largest single gain: it reproduced DA and the ratio of axial to transverse stiffness (1.96–1.99 against 1.93), which every isotropic generator put at 1.00. Perforation then raised Conn.D from 2.7 to 6.3 mm^−3^ (real 7.3), at a cost in anisotropy (DA 0.60) and in axial stiffness, which fell from 5% to 14% below real (10% and 20% at full resolution). The matched preset therefore suits studies of mechanics and the perforated preset studies of architecture. The match was similar for every specimen (mean |SMD| 1.35–1.82 for the perforated preset).

**Fig. 4.**
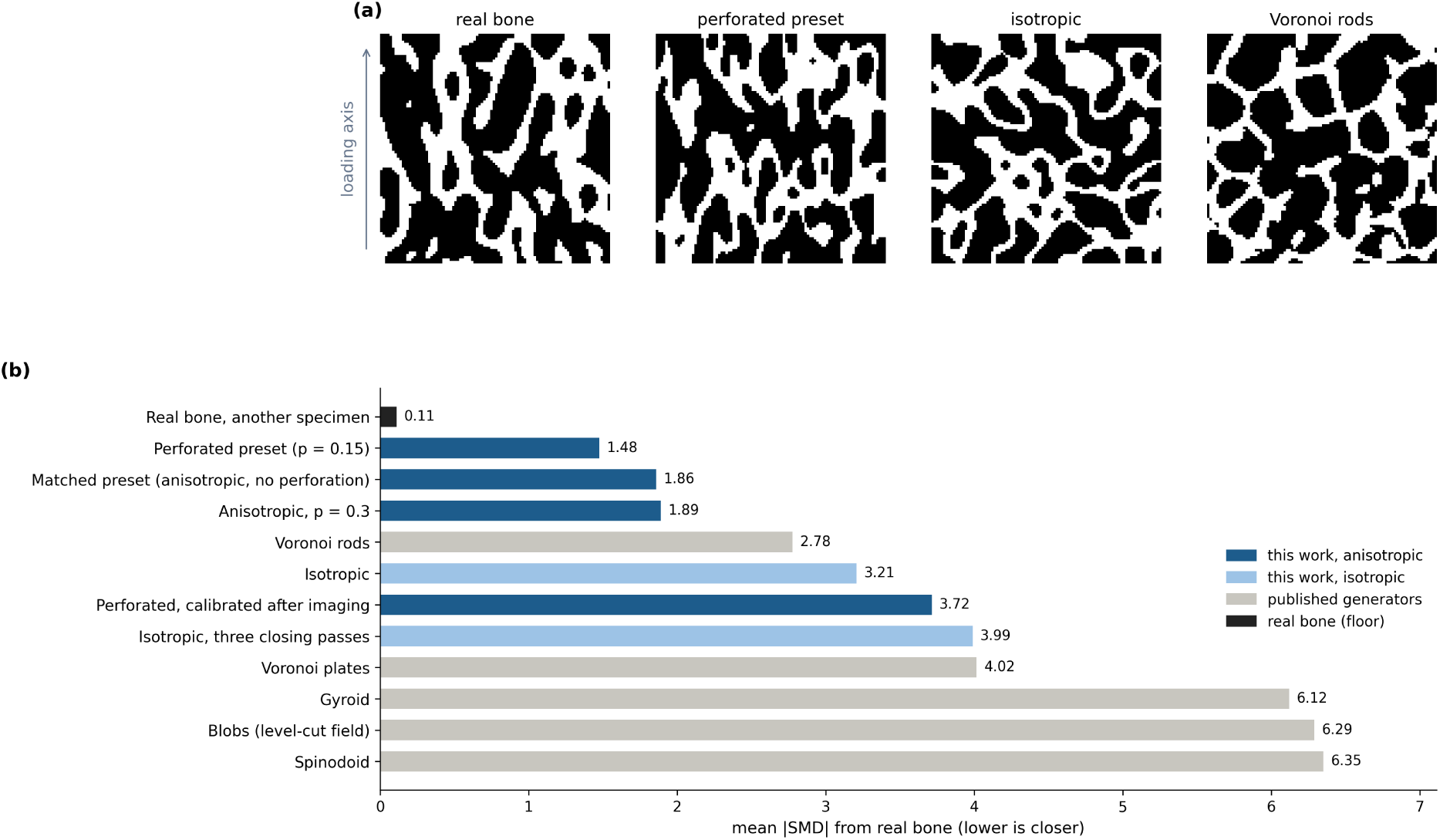
Benchmark of synthetic-bone generators against real vertebral micro-CT (44 cubes of 3.7 mm, 39 µm, five specimens). (a) Longitudinal slices, loading axis vertical, of cubes matched on BV/TV and Tb.Th to the same real cube; (b) mean absolute standardised difference from real bone over nine measures not used for matching, with a cube from another real specimen as the floor. Dark blue: generators of this work with anisotropy; light blue: isotropic versions; grey: published generators.

No generator was yet indistinguishable from real bone. A classifier two-sample test, which held out whole specimens, separated every generator from real cubes (accuracy 0.94–1.00, against 0.50 for two separate sets of real cubes), through many small, consistent differences rather than a single failure (Supplementary Note 3). The largest remaining difference, a specific bone surface (BS/BV) about 12% above real, came mostly from imaging: passing matched cubes through simulated micro-CT and the same segmentation as the real cubes reduced BS/BV from 15.9 to 14.5 mm^−1^ (real 14.2) and moved Tb.Sp and Conn.D towards real values (Supplementary Table S6). Synthetic and real bone should therefore be compared after the same imaging chain. Micro-FE also tests how stiffness scales with density. Fitting *E* = *α* (BV*/*TV)*^k^* across the 44 cubes gave *k* = 1.75 (95% bootstrap interval 1.56–1.89) axially and 2.52 (2.20–2.80) transversely for real bone, within the range of 1 to 3 reported for human trabecular bone (Zysset, 2003), and adding DA raised the explained variance of the log axial modulus from 90% to 98%. The anisotropic generators reproduced the steeper transverse scaling (1.50 axially and 2.68 transversely for the perforated preset), whereas blobs and spinodoid scaled with *k* between 3.5 and 3.9. Such steep scaling is expected of level-cut random fields, whose stiffness falls towards zero at a solid fraction where the solid stops forming a connected network (Soyarslan, Bargmann, Pradas and Weissmüller, 2018).

### DVC is accurate on real texture and as precise as spam

The DVC matches each sub-volume as a rigid translation, located by phase correlation and refined by Gauss–Newton iterations after an optional equalisation of local contrast (Methods; Supplementary Fig. S2). Its error against an exact answer on real texture was measured on a neutron tomography of concrete deformed by known fields, with independent noise added to both images (Fig. 5a–d; Supplementary Table S7). Sub-voxel shifts of 0–0.5 voxel were recovered with a root-mean-square (RMS) error of 0.004 voxel and no measurable bias, whereas phase correlation alone under-estimated a half-voxel shift by 0.16 voxel (Fig. 5b). Uniform compressions of 0.5–2% were measured to within 0.01 percentage points (Fig. 5c), and a smooth random field with displacements of up to 2 voxels with an RMS error of 0.07 voxel. Without contrast equalisation, in-plane strain was over-estimated by 3.4% (1.044% measured for 1.010% imposed), because contrast rises towards the edge of the cylinder; equalisation reduced the error to 0.4% and is on by default (Fig. 5e–h). On the same images, the local DVC of spam (Stamati et al., 2020), run with its default settings, measured uniform strains as well but gave displacement errors 1.5–5 times larger for rigid sub-voxel shifts (Supplementary Table S8).

**Fig. 5.**
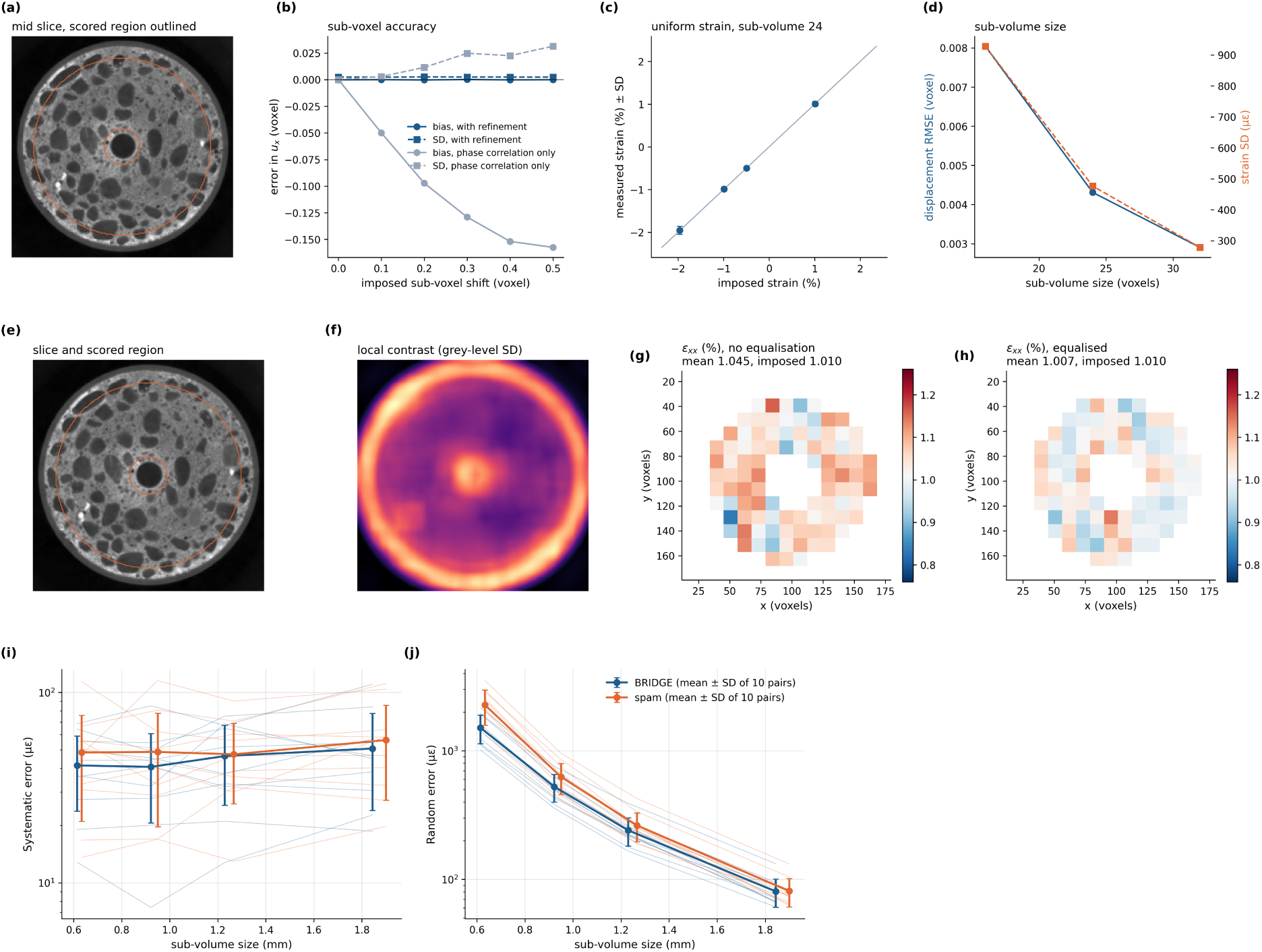
DVC accuracy and precision. (a–d) A neutron scan of concrete deformed by known fields (97 µm voxels, 2% noise, contrast equalised): (a) mid slice with the scored region; (b) bias and standard deviation of the measured shift against the imposed sub-voxel shift, with and without Gauss–Newton refinement; (c) measured against imposed uniform strain; (d) displacement and strain error against sub-volume size. (e–h) Contrast equalisation under 1% tension along *x* (sub-volumes of 24 voxels): (e) slice and scored region; (f) local contrast (grey-level standard deviation over a sub-volume), highest at the outer edge and around the central hole; (g) *ε_xx_* without and (h) with contrast equalisation; the means in (g) and (h) come from a separate run scored over the region shown in (e), so they differ in the third decimal from Supplementary Table S8. (i, j) Zero-strain test on ten pairs of repeated, unloaded scans of vertebral trabecular bone (39 µm): (i) systematic and (j) random strain error against sub-volume size for BRIDGE (blue) and spam (orange) on the same images. Thin lines are single pairs; symbols and bars are the mean ± SD over the pairs.

Precision on bone was measured on ten pairs of repeated, unloaded scans of porcine vertebrae (Palanca et al., 2016; Tozzi et al., 2017), in which any strain reported is error (Dall’Ara, Barber and Viceconti, 2014). The random error fell from 1,510 ± 378 microstrain with sub-volumes of 0.62 mm to 525 ± 128, 241 ± 60 and 81 ± 20 microstrain at 0.94, 1.25 and 1.87 mm, while the systematic error stayed between 41 and 51 microstrain (Fig. 5i,j; Supplementary Table S9). In scans with enough grey-level texture for DVC, sub-volumes of about 1.2 mm or more therefore keep the random error below 300 microstrain, small against the yield strain of trabecular bone of about 7,000 microstrain (Morgan and Keaveny, 2001). The errors were of the same order as those reported on the same scans with global and local codes (Tozzi et al., 2017), and fell roughly as the 2.7th power of the sub-volume size, close to the power of 5/2 expected when sub-volumes are matched independently (Supplementary Note 4). On the same pairs, spam had the same systematic error and a random error 48%, 19% and 9% higher at 0.62, 0.94 and 1.25 mm, and the same at 1.87 mm; 2.3% of its smallest sub-volumes did not converge, against none for BRIDGE. As spam was run with its default settings, this shows that BRIDGE performs at the level of an established open code rather than that it is more accurate in general.

### The workflow recovers known and real deformations

The whole workflow was run on a trabecular region of one vertebra (7.5 × 3.7 × 3.7 mm at 39 µm; Fig. 6a–f; Supplementary Table S10). The perforated preset matched its BV/TV, Tb.Th and DA within 2% but had 41% lower Conn.D, and micro-FE in 1% compression gave 5.44 GPa for the real bone and 4.62 GPa for the synthetic match (−15%), consistent with the benchmark. The micro-FE displacement of the real bone was then applied to the second, unloaded scan, so that the deformed image carried real noise and a real rigid offset (Comini et al., 2019). The DVC recovered the imposed field with an RMS error of 0.040 voxel (1.6 µm), for a true field of 1.02 voxels RMS, and measured a mean axial strain of −1.036% against −1.001%. DVC and micro-FE displacements correlated with *r* = 0.997 along the loading axis and *r* = 0.89 and 0.85 transversely, where the imposed displacement varied by only 3.6 and 4.3 µm (Fig. 6e). Local strains of single sub-volumes agreed less closely (*r* = 0.34), because differentiating the measured displacement amplifies its noise (Becker and Marrow, 2021; Stefanek et al., 2023; Valijonov et al., 2027). The real region was then cut into 128 cubes, and two principal components of their morphometrics (66% of the variance) were encoded on two qubits (Fig. 6f). From DICOM to encoded data took 172 s on a two-core computer and 231–265 s on a laptop (Supplementary Table S11).

**Fig. 6.**
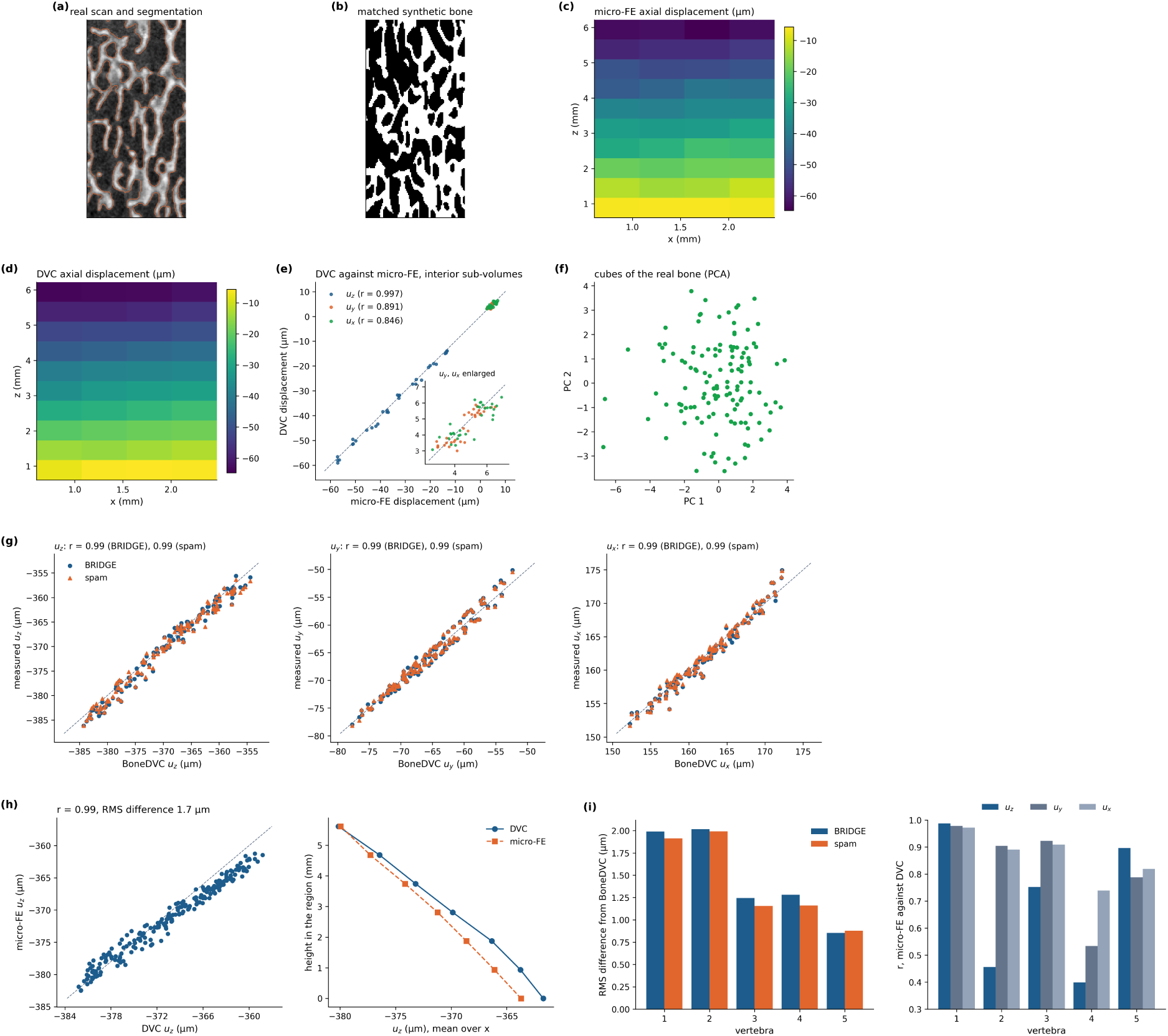
Case studies. (a–f) End-to-end case study on a vertebral specimen (Specimen 1, VOI4, 39 µm): (a) real scan with segmentation outline; (b) matched synthetic bone; (c) micro-FE axial displacement at the DVC sub-volume centres (1% compression); (d) axial displacement measured by DVC between the first scan and the second scan deformed by the FE field; (e) DVC against micro-FE displacement for interior sub-volumes; (f) cubes of the real bone reduced to two principal components for encoding in quantum states. (g–i) Loaded case study on five intact porcine vertebrae (50 N and 6,500 N, 39 µm): (g) displacements measured by BRIDGE (blue) and spam (orange) in the trabecular region of one vertebra, against the BoneDVC displacements published for the same scans, at the 120 BoneDVC nodes in the region; (h) the same vertebra: axial displacement from micro-FE driven by the DVC displacement on the faces of a box inside the region, against the DVC displacement at 210 nodes inside it, and its profile along the loading axis; (i) all five specimens: RMS difference of the BRIDGE and spam displacements from BoneDVC (left), and correlation between micro-FE and DVC displacement inside the box for each component (right), with the vertebrae numbered 1–5.

On a real deformation, five intact porcine vertebral segments scanned under 50 N and 6,500 N (Palanca, Oliviero and Dall’Ara, 2022; Dall’Ara and Palanca, 2021), BRIDGE differed from the published BoneDVC displacements by 0.85–2.0 µm RMS (at most 0.05 voxel; *r* ≥ 0.92 for every component), spam by 0.88–1.99 µm, and the two local codes from each other by 0.47–0.68 µm (Fig. 6g,i). Micro-FE driven by the measured displacement on the faces of a box inside the most deformed region reproduced the DVC displacement at 210 interior nodes with RMS differences of 0.9–1.7 µm (*r* = 0.97–0.99), for displacements that varied by 14–24 µm across the box, and gave a mean axial strain of −0.30% against −0.35% measured (Fig. 6h). In the other four vertebrae, the axial displacement varied by only 5–10 µm across the box, so differences of the same size (0.6–2.2 µm) lowered the correlations to 0.40–0.92 (Fig. 6i). As in earlier validations of micro-FE against DVC (Zauel et al., 2006; Chen et al., 2017; Costa et al., 2017), displacement agreed closely once the boundary conditions were replicated. Local strain agreed much less well (*r* = 0.13), in line with the weaker strain correlations of Zauel et al. (2006).

### The choice of reduction decides what the encoded data retain

The quantum bridge turns each sample of a dataset into a feature vector, reduces it to a few components and encodes them as rotation angles or amplitudes, storing the transform so that new samples are encoded in the same way (Fig. 7a–e; Methods). For two groups of synthetic cubes with low and high BV/TV, two principal components of the morphometrics separated the groups and four explained 98% of the variance. With 100 samples per group (Fig. 7f), PCA and UMAP both separated the groups perfectly on morphometrics, UMAP with tighter clusters (silhouette coefficient, which is 1 for perfectly separated groups, 0.85 against 0.52). On raw image features, with each cube resampled to 12^3^ voxels, PCA still separated them (accuracy 1.00, silhouette 0.67), because its first component follows the bone fraction, but UMAP did not (accuracy 0.615, silhouette 0.06). UMAP builds its embedding from the nearest neighbours of each sample (McInnes, Healy and Melville, 2018), and in raw voxel values these are set by the random placement of trabeculae rather than by the group. UMAP therefore suits morphometric features better than raw voxel values; in our earlier study, it gave the best quantum-kernel results on texture features (Florez et al., 2026). On morphometrics it was stable over ten random seeds (Procrustes disparity 0.01–0.14, where 0 means identical shapes), and going back from it through the nearest stored sample was nearly as accurate as the exact inverse of PCA (0.27 against 0.20 standard deviations per feature; Supplementary Fig. S8). The typical value of the angle-encoding kernel between different samples fell from 0.64 to 0.33 for PCA and from 0.48 to 0.31 for UMAP between two and eight qubits, the onset of the concentration described by Thanasilp et al. (2024).

**Fig. 7.**
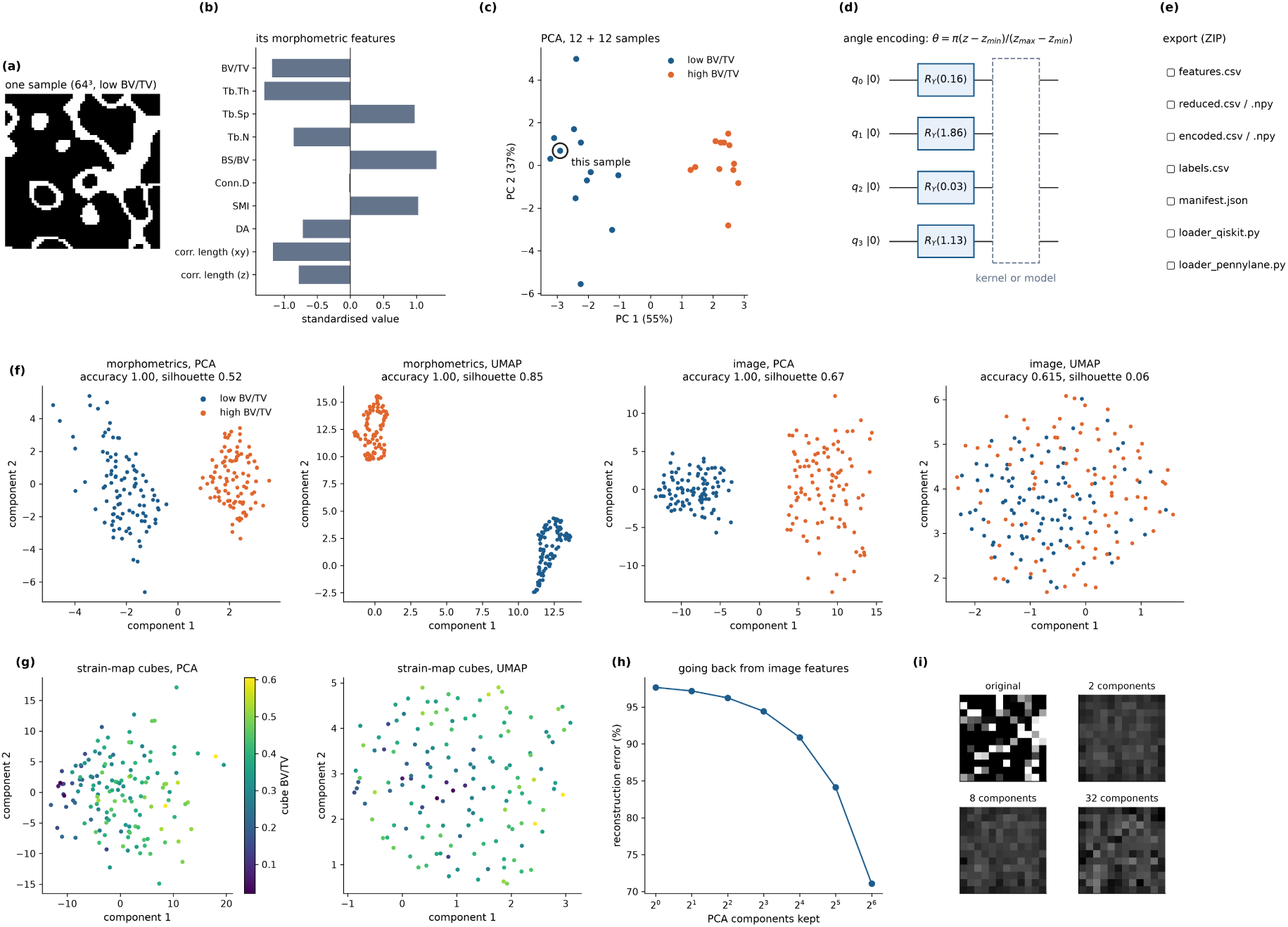
The quantum bridge. (a) One synthetic sample (64^3^ voxels, low BV/TV); (b) its morphometric features, standardised over the dataset; (c) PCA of 12 low– and 12 high-BV/TV samples, with this sample circled; (d) its first four components encoded as rotation angles, one *R_Y_* gate per qubit; (e) the output files, which include the transform (means, standard deviations, components and angle ranges) so that new samples are encoded in the same way. (f–i) Dimension reduction at script scale (100 samples per group, 64^3^ voxels): (f) two-component PCA and UMAP of morphometric and image features, with cross-validated accuracy and silhouette; (g) PCA and UMAP of 144 cubes of a micro-FE von Mises strain field, coloured by cube BV/TV; (h) reconstruction error of image features against the number of PCA components kept; (i) one slice of a cube and its reconstruction from 2, 8 and 32 components.

Strain maps reduce in the same way: the first principal component of 144 cubes of a micro-FE von Mises strain field was correlated with the bone fraction of the cube (|*r*| = 0.67; Fig. 7g). Going back from reduced image features showed the limit of a linear reduction of random microstructures. The reconstruction error was 97% with two components and 71% with 64 (Fig. 7h,i), so a few components recover how much bone a cube holds but not where its trabeculae lie. Run time and memory are reported in Supplementary Note 7 and Supplementary Fig. S4: generation, morphometrics and DVC scaled roughly with the number of voxels, whereas full-resolution micro-FE was limited by memory, needing 13 GB for a 128^3^ volume and 25 GB for 192^3^.

## Discussion

BRIDGE brings generation, simulation, correlation and data reduction into one open workflow whose parts are verified against exact answers and validated against real data, in the sense of Oberkampf and Roy (2010) and the ASME V&V 40 standard (ASME, 2018). What it adds is the coupling of these steps. Synthetic bone calibrated to measured morphometrics can be deformed by its own micro-FE solution and used to test DVC, or any other image-correlation method, against an exact answer, and the same volumes or their strain maps can be reduced and encoded for quantum models. It does not replace established tools. BoneJ remains the reference for detailed morphometrics, and spam offers affine shape functions, global DVC and production-scale analysis (Stamati et al., 2020; Mendoza et al., 2019). BRIDGE follows their definitions so that results stay comparable. The browser application makes the workflow usable without programming, and shows the result of each step, and for imposed deformations its error, as the user goes.

The benchmark shows that a simple field model, calibrated on two numbers and given the anisotropy and perforation of real bone, came closer to real vertebral bone than the published families tested here, though not so close that a classifier could not tell them apart. Among those families, Voronoi rods came closest to bone and the gyroid and spinodoid were much further from it, in line with the findings of Vafaeefar et al. (2023) for structures matched on volume fraction. The stiffness deficit of the field model, 14–15% at matched BV/TV (about 20% at full resolution) lies within the error of relationships that predict stiffness from volume fraction and fabric (Zysset, 2003; Gross, Pahr and Zysset, 2013). In 743 human samples, volume fraction and fabric explained 97% of the variance of micro-FE stiffness, and other morphological measures added little (Maquer, Musy, Wandel, Gross and Zysset, 2015). The small remainder still matters when two structures are compared one to one: the synthetic and real bone of the case study, matched in density, thickness and fabric, differed mainly in connectivity and by 15% in stiffness. Micro-FE stiffness, and the same imaging chain for real and synthetic bone, therefore belong in any validation of synthetic bone. Data-driven generators (Ji et al., 2026; Xiang and Wang, 2027) could be trained and tested on datasets of this kind, in which every sample has a recorded seed and known morphometrics.

The DVC reached sub-voxel accuracy for rigid motion, strain nearly free of bias after contrast equalisation, and a random error consistent with other local and global approaches on the same or similar scans (Dall’Ara, Barber and Viceconti, 2014; Palanca et al., 2015; Dall’Ara et al., 2017; Tozzi et al., 2017; Peña Fernández et al., 2018; Slive et al., 2026). Because sub-volumes are matched as rigid translations, the random error grows with the applied strain; an affine shape function would reduce this, but a direct implementation was biased by image noise and was not adopted. At the loads of the case studies, displacement rather than local strain was the reliable quantity for validating micro-FE, because differentiation amplifies measurement noise (Becker and Marrow, 2021). A larger load, steeper strain gradients, for example near a lesion or an endplate, or less noisy images would allow local strain to be compared as well.

The quantum bridge stops at the encoded data. It records how images are translated into the quantum domain, a step that can decide how quantum and classical models compare. In our tests, the choice of reduction decided whether groups of bone were separated at all, and kernel values concentrated as qubits were added. Once this translation is reliable, quantum processing may help with data that DVC handles poorly, such as very high– or very low-resolution images, if the computational advantage expected of it is realised. The bridge also supplies the classical parts of the quantum image correlation (QIC) pathway that we plan to develop: synthetic volumes with known morphometrics, known deformations, a classical DVC on the same sub-volume pairs, and the reduction and encoding between them. The reduced representations can also serve as compact, documented summaries of large imaging datasets, and the reverse path, from reduced data back to images, will be needed once QIC produces results in the reduced domain. Data-driven image mechanics (Soar et al., 2024; Valijonov et al., 2027) could be trained on the same ground truth.

For studies of stiffness and strain we recommend the matched preset, and for studies of architecture and connectivity the perforated preset; in either case, real and synthetic bone should be compared after the same imaging chain and with micro-FE stiffness. For DVC on bone at 39 µm, sub-volumes of about 1.2 mm or more keep the random strain error below 300 microstrain, and running the known-deformation test on the scan itself gives the error on that texture in about a minute. The study has limitations. The benchmark rests on one dataset of porcine vertebral bone. Segmentation used a threshold for each cube because the scans are not calibrated to density. The micro-FE assumes linear elasticity, small strains and uniform tissue, with a default modulus of 18 GPa (Niebur et al., 2000). The same value was used by Fraterrigo et al. (2026); it is higher than the 10–12 GPa of some micro-FE studies (Pistoia et al., 2002; Gross, Pahr and Zysset, 2013) but below the 20 GPa of Pahr and Zysset (2009). The browser bins scans above about 8 million voxels, so full-resolution work relies on the scripts. Tiling of large scans, per-sample calibration of anisotropy and connectivity, and nonlinear and failure models, which have been combined with DVC boundary conditions to predict microdamage (Peña Fernández et al., 2022), are the next steps.

In conclusion, the study has five main findings. Matching bone volume fraction and trabecular thickness is not enough to make synthetic bone realistic: anisotropy gave the largest improvement and perforation brought connectivity close to that of real bone, at some cost in stiffness, but a classifier could still tell the two apart. Agreement with BoneJ depended on matching its algorithms as well as its definitions. A local DVC that matches rigid sub-volumes was at least as precise on bone as an established open code, and equalising local contrast removed most of the strain bias found on a real texture. At the loads studied, micro-FE and DVC agreed closely in displacement but only weakly in local strain, so displacement is the quantity on which to validate them. Finally, the choice of reduction decides what the encoded data retain: PCA separated the groups of bone from both morphometrics and images and can be inverted, whereas UMAP gave tighter clusters from morphometrics but failed on raw images. With known architecture, known deformation and encoded data in one workflow, BRIDGE supports the validation of image-correlation methods and the step from classical to quantum analysis of bone mechanics.

## Methods

### Implementation and availability

BRIDGE consists of a Python library (the package trabecular), which holds every calculation; a Streamlit web application whose pages follow the workflow (load and segment, generate, simulate, measure, compare, view and export, and the quantum bridge); and command-line scripts that produce every result reported here. Scans larger than about 8 million voxels are binned on upload by an integer factor, with the voxel size scaled accordingly, so that the browser stays responsive; full-resolution data are analysed with the scripts. Every result can be exported as NIfTI, TIFF or NumPy volumes with CSV and JSON tables and a manifest of voxel size, axis order and software version. BRIDGE is distributed as a container image for x86-64 and ARM64 processors and as a library installed with pip, with every dependency pinned. Development follows established practice for research software (Sandve et al., 2013; Wilson et al., 2014). The code is under version control and released under the MIT licence; 273 automated tests, including known-answer checks of the solvers, recovery of known deformations by the DVC and a headless load of every page, run on Python 3.11 and 3.12 on every change; and an in-app self-check runs eight known-answer cases in a few seconds. Every generated volume takes an explicit random seed, recorded with each sample, and each script saves the numbers behind its figure. Most results were computed on a two-core computer with 7 GB of memory and the rest on a laptop (Intel Core i7-13700H, 14 cores, 32 GB), on which the run times were also repeated. The browser workflow, deployment and extension points are described in the Supplementary Methods.

### Data

The generator benchmark and the DVC precision study use an open dataset (Palanca, 2016) of five porcine thoracic vertebrae (T1–T3), potted in poly(methyl methacrylate) (PMMA), augmented with acrylic cement and scanned twice without load or repositioning (XTH225, Nikon Metrology; 39 µm isotropic voxels; Palanca et al., 2016; Tozzi et al., 2017). Two volumes of interest (VOIs) were used: VOI1, the largest region inscribed in all vertebrae (300 × 300 × 432 voxels), and VOI4, a smaller region of trabecular bone (152 × 152 × 432 voxels; Tozzi et al., 2017). For the benchmark, the first scan of each VOI was tiled into cubes of 96^3^ voxels (3.7 mm), and cubes containing cortex or cement were excluded automatically (Fig. 2a), leaving 44 of 200. Each cube spans about five and a half intertrabecular lengths, more than the three to five recommended for a representative region (Bouxsein et al., 2010). For the precision study, the two scans of each specimen and VOI form ten pairs with no deformation between them. The end-to-end case study used a region of 192 × 96 × 96 voxels cut from the centre of VOI4 of one specimen, at least 1.1 mm from its sides.

The loaded case study uses in situ compression tests of porcine vertebral segments with published BoneDVC and micro-FE results (Palanca, Oliviero and Dall’Ara, 2022; Dall’Ara and Palanca, 2021). The middle vertebra of each segment was scanned at 39 µm (VivaCT80, Scanco) under a 50 N preload and under a 6,500 N axial load applied through the intervertebral discs. Five intact segments were used: T8–T10 of specimen 544; T8–T10, T10–T12 and T12–T14 of specimen 551; and T8–T10 of specimen 552. For each, a trabecular region of 360 × 260 × 300 voxels in the centre of the vertebral body was cut from both scans, with the loaded one shifted by the rigid motion of the bone, and the two were correlated with sub-volumes of 48 voxels (1.87 mm) on a 24-voxel grid. For micro-FE driven by the measured displacement, a box of 192 × 144 × 180 voxels inside the region was segmented by Otsu’s threshold and binned threefold (117 µm elements), and the BRIDGE DVC displacement was prescribed at every bone node on its six faces.

DVC accuracy on real texture was measured on a neutron tomography of low-permeability concrete from the spam datasets (Yehya et al., 2018), included in DVC Challenge 2.0 (Tong et al., 2026), binned eightfold to 97 µm voxels (200 × 200 × 188 voxels).

### Segmentation and morphometrics

Volumes are read from TIFF, DICOM (ordered by slice position), NIfTI or NumPy files and segmented by Otsu’s threshold (Otsu, 1979), as available in Fiji (Schindelin et al., 2012), a manual threshold or a supplied mask; the cortical shell can be removed by eroding the bone envelope. BRIDGE re-implements the definitions and algorithms of BoneJ (Doube et al., 2010; Domander, Felder and Doube, 2021), following the guidelines for micro-CT of bone (Bouxsein et al., 2010). BV/TV is the fraction of bone voxels. Tb.Th and Tb.Sp are the means of the sphere-fitting local thickness of the bone and of the marrow (Hildebrand and Rüegsegger, 1997a), with exact Euclidean distance-transform radii and the surface correction of Dougherty and Kunzelmann (2007). Tb.N is the inverse of the mean spacing of the mid-axes, 1*/*(Tb.Th + Tb.Sp). BS/BV is computed on a marching-cubes surface (Lorensen and Cline, 1987). Connectivity density is

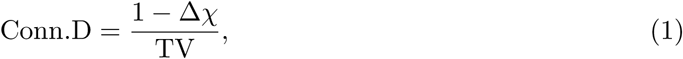

where TV is the volume of the region and Δ*χ* the Euler characteristic of the bone (26-connected) corrected for trabeculae cut by the faces of the region, Δ*χ* = *χ* − *χ_F_ /*2 + *χ_E_/*4 − *χ_V_ /*8, with *χ_F_*, *χ_E_* and *χ_V_* the Euler characteristics on its six faces, twelve edges and eight corners (Odgaard and Gundersen, 1993). The degree of anisotropy, DA = 1 − *λ*_min_*/λ*_max_, is obtained from the mean-intercept-length fabric tensor (Harrigan and Mann, 1984), with lines cast in 300 random directions and an ellipsoid fitted as in BoneJ (0 for isotropy). The structure model index (SMI) is computed from the change in surface on a one-voxel dilation (Hildebrand and Rüegsegger, 1997b). It is reported but not scored, because it becomes negative where the bone surface is mostly concave, as at the BV/TV of the vertebral cubes, and then no longer separates plates from rods (Salmon et al., 2015). The correlation lengths in the transverse plane and along the loading axis are defined here as the distances at which the normalised two-point correlation of the bone (Torquato, 2002) falls to 1*/e*.

The vertebral scans are not calibrated to mineral density, and their grey levels differ between scans (Otsu thresholds from 9,600 to 17,100 grey values), so the single global threshold recommended when mineralisation does not differ between groups (Bouxsein et al., 2010) could not be applied. Each cube was therefore smoothed by a Gaussian filter (*σ* = 0.8 voxel) and thresholded on its own histogram, and bone components of fewer than 50 voxels were removed (Fig. 2b,c). The segmentation of every cube was checked against the greyscale image slice by slice.

### Synthetic bone generation

White noise *ξ*(**x**) on the voxel grid is smoothed by an anisotropic Gaussian kernel and normalised,

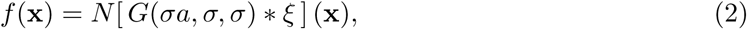

where *σ* (voxels) sets the length scale, *a* ≥ 1 stretches the field along the loading axis *z*, and *N* denotes normalisation to zero mean and unit variance. The field is sampled at positions moved by a smooth random vector field **d**(**x**) of amplitude *A* and correlation length *σ_w_*, *f̃*(**x**) = *f* (**x** + **d**(**x**)), which bends the walls so that they meet at irregular angles. Bone is placed where the warped field is close to zero,

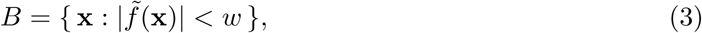

which gives connected walls rather than the isolated blobs of a level cut. The half-width *w* is found by bisection so that, after morphological closing, removal of small components and Gaussian rounding of the surface (standard deviation *s*), BV/TV meets its target within 0.005, and *σ* is adjusted by bisection between 0.8 and 6 voxels until the mean Tb.Th meets its target within 10 µm. Optional perforation marks as marrow the fraction *p* of the volume where a second, independent field *g*, coarser by a factor *c*, is highest:

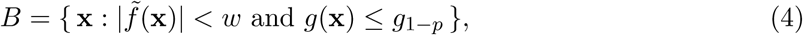

where *g*_1_*_−p_* is the (1−*p*) quantile of *g*; with *p* = 0 the same random numbers give the unperforated structure. The matched preset uses *a* = 2, one closing pass and *p* = 0; the perforated preset adds *p* = 0.15, *c* = 2 and *s* = 0.8; both use *A* = 1.2 voxels and *σ_w_*= 12 voxels. All parameters are listed in Supplementary Table S1.

In the benchmark, each generator was matched to every real cube on BV/TV and Tb.Th and judged on nine measures: Tb.Sp, Tb.N, BS/BV, Conn.D, DA, the two correlation lengths, and the axial and transverse micro-FE modulus relative to the tissue modulus. For each measure, the difference of means was expressed in standard deviations of the real cubes (SMD), and the overall score is the mean |SMD|. As a floor, each real cube was paired with the most similar cube from another specimen. The published families were re-implemented from their descriptions and matched in the same way: a level-cut Gaussian field (‘blobs’, as in PoreSpy; Gostick et al., 2019), a spinodoid structure (Kumar et al., 2020), a gyroid lattice (Al-Ketan and Abu Al-Rub, 2019), Voronoi rods along the cell edges, related to the dual lattice of Vafaeefar et al. (2023), and Voronoi plates along the cell faces, as in closed-cell foams (Gibson and Ashby, 1997). In the classifier two-sample test (Lopez-Paz and Oquab, 2016), a logistic regression labelled cubes as real or synthetic from the nine measures and was scored by cross-validation, with all cubes of a specimen and their matches kept in the same fold. Exponents of *E* = *α* (BV*/*TV)*^k^* were fitted on logarithmic scales, with 95% bootstrap intervals.

### Micro-finite-element analysis

The micro-FE follows the standard voxel-based approach (van Rietbergen et al., 1995). The voxel solver meshes each bone voxel as an eight-node hexahedron, and the tetrahedral solver splits each voxel into six linear tetrahedra using scikit-fem (Gustafsson and McBain, 2020). Both solve small-strain linear elasticity,

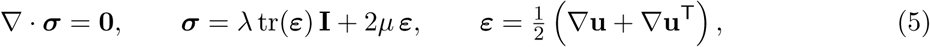

with Lamé constants from the tissue modulus *E_b_* and Poisson’s ratio *ν*. The tissue is isotropic, with *E_b_* = 18 GPa by default, close to effective tissue moduli calibrated against experiments (Niebur et al., 2000), and *ν* = 0.3 (Pistoia et al., 2002; Fraterrigo et al., 2026). The modulus can instead be mapped from the greyscale, *E* = *E_b_*(*I/I*_ref_)^2^. In the voxel solver, *I*_ref_ is the mean intensity of the bone and *I/I*_ref_ is limited to the range 0.01–1.5. In the tetrahedral solver, *I*_ref_ is 255, the maximum of an 8-bit image, and *E* is limited to the range from 100 MPa to *E_b_*. This option was not used for the results reported here. The exponent of 2 is an assumption: it lies within the range of 1 to 3 reported for the volume fraction of whole specimens (Zysset, 2003), and a micro-FE study that mapped the modulus from density within each specimen used 1.49 (Zojaji, Van Klei and Ploeg, 2026). Because the model is linear, the benchmark reports moduli relative to *E_b_*. In compression and tension the bottom face is fixed axially and the top face displaced by *ε*_0_*H*; the voxel solver uses frictionless ends and the tetrahedral solver clamped ends, so results are compared within one solver. Torsion rotates the top face about *z* (Supplementary Fig. S1). The apparent modulus is

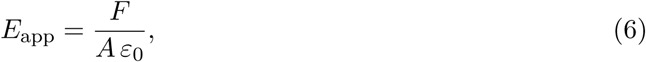

where *F* is the reaction force and *A* the cross-sectional area. Only bone connected to both loaded faces through shared voxel faces is meshed. Systems above 20,000 unknowns are solved by conjugate gradients to a relative residual of 10*^−^*^6^, preconditioned by smoothed-aggregation algebraic multigrid with the rigid-body modes as the near-null space (Bell et al., 2023). The solvers report the apparent modulus and, per element, the six strain components, the von Mises equivalent strain and the maximum principal strain, mapped back to the voxel grid. For validation against DVC, measured displacements can be prescribed at every bone node on the faces of a region. At 39 µm a vertebral trabecula spans about six voxels; masks binned twofold, as in the benchmark and the case study, keep about 2.9 elements across it, slightly below the three to four recommended (Bouxsein et al., 2010; Supplementary Note 1).

### Digital volume correlation

The DVC is a local method (Dall’Ara and Tozzi, 2022): the reference scan is divided into cubic sub-volumes of side *b* on a grid of spacing *s*, and each is matched independently in the deformed scan (Supplementary Fig. S2). It follows the rationale of the local DVC of spam (Stamati et al., 2020), which we used in earlier work (Soar et al., 2024; Sensini et al., 2024), but the implementation is our own and differs in three ways: each sub-volume is located by phase correlation, so no initial guess is needed; it is refined as a rigid translation on a cubic-spline interpolation, rather than as an affine transformation on a linear one; and local brightness and contrast can be equalised. The displacement **u** minimises

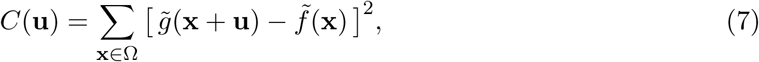

where 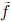 and 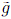 are the reference and deformed images minus their means over the sub-volume Ω. The starting value is the peak of the phase correlation of the two sub-volumes, located to 1/20 of a voxel by upsampled phase correlation (Guizar-Sicairos, Thurman and Fienup, 2008), and it is refined by Gauss–Newton iterations,

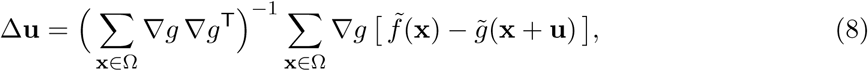

with *g* and ∇*g* evaluated by cubic-spline interpolation, until every component of the update is below 0.001 voxel or after 12 iterations; an ill-conditioned sub-volume (condition number above 10^8^) keeps its phase-correlation estimate. Sub-volumes less than 25% covered by the mask are skipped, shifts larger than half a sub-volume are rejected, and vectors that disagree with their neighbours are replaced by the median of their 26 neighbours by the normalised median test (Westerweel and Scarano, 2005). Strains are central differences of the displacements of neighbouring sub-volumes. Equalisation subtracts a Gaussian-smoothed copy of the scan (*σ* = 6 voxels) and divides by the local standard deviation over the same scale; it is on by default in the application and the scripts. By default *s* = *b/*2; independent sub-volumes (*s* = *b*) were used for the precision study, so that errors are not correlated between neighbours (International Digital Image Correlation Society, 2018).

In the known-deformation test, a volume is deformed by a chosen field (a rigid translation, a uniform strain, a smooth random field or a micro-FE displacement, in which the marrow takes the displacement of the nearest bone) by backward warping, *g*(**x**) = *f* (**x** − **u**(**x**)), so that the displacement expected at a reference point **X** solves

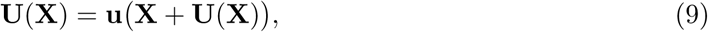

which is found by fixed-point iteration; a uniform strain *e* then reads as *e/*(1 − *e*). On the concrete scan, independent Gaussian noise of 2% of the grey range was added to both images, and errors were scored on the 1,164 sub-volumes of 24^3^ voxels inside the concrete. In the zero-strain test, the systematic error is the mean absolute value of the mean of the six strain components, and the random error the mean of their standard deviations (Tozzi et al., 2017). spam 0.9.1 (spam.DIC.ldic) was run with its default settings (affine shape function, linear interpolation), seeded on the bone scans by a global rigid registration, and its strains were computed from its sub-volume displacements as for BRIDGE.

### Comparison of simulated and measured fields

Simulated and measured fields are resampled to the coarser of their voxel sizes, cropped to their common extent and aligned by a translation found by phase correlation; rotations are not corrected. They are then compared by the normalised cross-correlation (NCC), the usual matching criterion of local DVC (Peña Fernández et al., 2018), used here on whole fields,

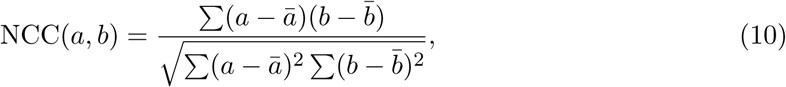

together with the RMS difference and the means of both fields, because NCC is unchanged by a uniform scale or offset.

### Quantum bridge

A micro-CT cube of 64^3^ voxels holds 262,144 numbers, which would need as many qubits with angle encoding, or 18 qubits with amplitude encoding but a state-preparation circuit far too deep for current devices (Preskill, 2018); a volume must therefore be summarised by a few numbers before it is encoded. Each sample of a dataset (a synthetic group, cubes cut from a scan, or cubes of an FE strain or DVC displacement map treated as images) becomes a feature vector: its morphometrics, about ten numbers, or its image resampled to a coarse grid such as 12^3^ voxels. The features are standardised and reduced by PCA (Jolliffe and Cadima, 2016), UMAP (McInnes, Healy and Melville, 2018) or t-distributed stochastic neighbour embedding (t-SNE; van der Maaten and Hinton, 2008). PCA is the default because it is deterministic and can be inverted: a new sample **x** is mapped to

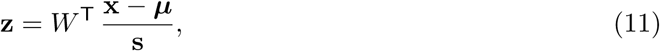

with ***µ*** and **s** the feature means and standard deviations and *W* the component matrix, and mapped back by **x̂** = **s** ⊙ (*W* **z**) + ***µ***, exact up to the discarded components. UMAP is offered because it was the reduction with which a quantum kernel matched its classical counterpart (Florez et al., 2026); it places new samples approximately, and the way back from it uses its inverse transform or the nearest stored sample. t-SNE cannot place new samples and serves visualisation only. Angle encoding maps component *j* of sample *i* to

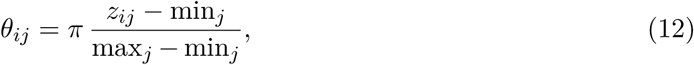

applied as *R_Y_* (*θ_ij_*) on qubit *j*; amplitude encoding pads the vector to length 2*^n^* and normalises it. Angle encoding needs one qubit per component at constant depth, whereas amplitude encoding needs ⌈log_2_ *d*⌉ qubits for *d* components but, for an arbitrary state, a number of gates that grows exponentially with the number of qubits (Möttönen et al., 2005); the choice also affects robustness to noise (LaRose and Coyle, 2020). The output holds the features, components, encoded data and labels, the parameters of the transform, so that new samples are encoded in the same way, and example loaders for Qiskit Machine Learning (Sahin et al., 2025) and PennyLane (Bergholm et al., 2018). No quantum computation runs in the platform. Separation of groups was scored by the five-fold cross-validated accuracy of a logistic regression on the reduced components and by the mean silhouette coefficient (Rousseeuw, 1987).

## Data availability

The repeated micro-CT scans of porcine vertebrae are available from figshare (https://doi.org/10.6084/m9.figshare.4308926.v2; Palanca, 2016). The scans of loaded porcine vertebrae, with the BoneDVC and micro-FE results, are available from ORDA (https://doi.org/10.15131/shef.data.16732441; Dall’Ara and Palanca, 2021). Both datasets are released under a CC BY 4.0 licence. The neutron tomography of concrete is distributed with the spam tutorial datasets on Zenodo (https://doi.org/10.5281/zenodo.3888347; Yehya et al., 2018), also under a CC BY 4.0 licence. The segmented bone cubes and the results of this study can be reproduced from these data with the scripts in the code archive (see Code availability).

## Code availability

All code for segmentation and morphometrics, synthetic bone generation, micro-FE, DVC, the comparison of fields and the preparation of reduced, encoded data, together with the browser application, container definition, tests and the scripts that produce every figure, is publicly available at https://github.com/BellaZZ23/bridge and archived on Zenodo (version 1.0.0; https://doi.org/10.5281/zenodo.25285371). The synthetic specimens used in this study can be regenerated exactly from the presets and random seeds given in the code. The repository is released under the MIT licence.

## Acknowledgements

The authors acknowledge support from the School of Engineering and the School of Computing and Mathematical Sciences within the Faculty of Engineering and Science at the University of Greenwich. J.L.H. acknowledges support from Research England’s ‘Expanding Excellence in England’ grant via the “Multi-scale Multi-disciplinary Modelling for Impact” (M34Impact) programme. E.A. acknowledges support from the National Quantum Computing Centre (NQCC) at the Rutherford Appleton Laboratory and the Yusuf Hamied Department of Chemistry at the University of Cambridge.

