## Supplementary Information for "BRIDGE: an open-source framework for processing trabecular bone micro-CT scans, strain data and quantum data encoding"

[1] School of Engineering, University of Greenwich, United Kingdom
[2] Predictive Imaging Lab, University of Greenwich, United Kingdom
[3] School of Computing and Mathematical Sciences, University of Greenwich, United Kingdom
[4] ISIS Neutron & Muon Source, Rutherford Appleton Laboratory, United Kingdom
[5] The Faraday Institution, Harwell Science and Innovation Campus, United Kingdom
[6] National Quantum Computing Centre, Rutherford Appleton Laboratory, Didcot, United Kingdom
[7] Yusuf Hamied Department of Chemistry, University of Cambridge, United Kingdom
[*] Corresponding authors: isabella.florez@greenwich.ac.uk; g.tozzi@greenwich.ac.uk


The main text refers to the figures and tables of the main article as Fig. 1–7 and Table 1, and to those of this document as Supplementary Figs. S1–S8 and Supplementary Tables S1–S12.

#### Supplementary Methods

##### Using the platform

A typical session follows the workflow from start to finish. The user uploads a micro-CT scan (TIFF, DICOM, NIfTI or NumPy) on the data-loader page, which reads the voxel size, segments the bone, isolates the trabecular region and measures its morphometrics. These values are passed to the generator as targets, and a synthetic volume matched to the BV/TV and Tb.Th of the scan is generated in a few seconds. The micro-FE page then solves a compression, tension or torsion test on the real or the synthetic volume; the displacement and strain computed in each element are written back onto the voxel grid of the scan, so that they can be viewed, and compared with the image and with DVC, voxel by voxel. The DVC page either measures the deformation between two scans, for example real scans acquired before and under load, or deforms a volume by a known field, including the FE displacement, and reports the error of the measurement, while the pipeline page runs generation and FE in one pass and compares simulated and measured fields on a common grid. Finally, the 3D viewer shows the volume with a displacement or strain field from micro-FE or DVC, and every result, with its metadata, is exported from the sidebar or passed to the dimension-reduction page for encoding in quantum states. Every page can also start from demonstration data, so no scan is needed to try the platform.

Scans larger than about 8 million voxels (roughly $200^3$ voxels) are reduced on upload by an integer binning factor, which merges each group of neighbouring voxels into one, until they fall below this size; the voxel size is scaled by the same factor, so that measurements stay in physical units and the browser stays responsive. Full-resolution data are analysed with the command-line tools, viewed with the optional full-resolution service, or exported for a cluster.

Every result can be exported as Neuroimaging Informatics Technology Initiative (NIfTI), Tagged Image File Format (TIFF) or NumPy volumes with comma-separated values (CSV) and JavaScript Object Notation (JSON) tables, bundled with a manifest recording voxel size, axis order and software version.

The application runs in a current desktop browser, and the 3D viewer needs WebGL. Most results in this paper were computed on a two-core computer with 7 GB of memory and the rest on a laptop, on which the run times were also repeated. Full-resolution micro-FE above about 2 million voxels needs more memory than that computer has and is run with the scripts on a larger machine (Supplementary Note 7). For local or server use, BRIDGE is distributed as a container image based on Python 3.11, built from one file for x86-64 and ARM64 processors; a single command starts it on port 8501, an optional password restricts access on a shared server, and an optional anonymous usage log and feedback form support evaluation. For scripted use, the library installs with pip into any Python 3.11 or later environment, with every dependency pinned to the version tested.

#### Comparison of fields

Alignment has two steps. Both fields are first resampled to the coarser of the two voxel sizes (linear interpolation for scalar fields, nearest neighbour for masks) and cropped to their common extent; the translation between them is then found by phase correlation of the normalised fields to a quarter of a voxel and applied to the moving field, and a strain field follows the same translation. Only a translation is corrected, not a rotation. The fields compared in this paper come from repeated or loaded scans of the same specimen in the same holder, between which the specimen rotates very little; correcting a rotation would also require rotating the components of the displacement and strain fields, which is not implemented. NCC measures the similarity of the patterns but is unchanged when one field is multiplied by a constant or shifted by one, so a simulation that is uniformly too stiff or too compliant can still give an NCC close to 1. It is therefore always reported with the RMS difference and the means of both fields, which show such scale and offset errors. The similarity measure is a pluggable component, so that other measures can be compared on the same data; only NCC is enabled in the public release.

#### Choice of encoding

The two encodings trade circuit width against depth. Angle encoding needs one qubit per component and a single layer of rotations, so its depth is constant but the number of qubits grows with the number of components. Amplitude encoding needs only $\lceil \log_2 d \rceil$ qubits for $d$ components, but preparing an arbitrary state in general takes a number of gates that grows exponentially with the number of qubits (Möttönen et al., 2005). The choice of encoding also affects how robust a quantum classifier is to noise (LaRose and Coyle, 2020). With the four to eight components used here, both encodings are small. Features are standardised before reduction because they have different units and scales (BV/TV is a fraction, Tb.Th is in micrometres and Conn.D per cubic millimetre), and PCA would otherwise be dominated by whichever has the largest numerical spread (Jolliffe and Cadima, 2016). For PCA, the means, standard deviations, components and angle ranges stored with the output encode a new sample exactly as the training set was. For

UMAP, the fitted model is saved with the output and places new samples approximately, by their neighbours in the training set. Values outside the range of the training set give angles outside $[0, \pi]$, which are not clipped, so that such samples can be recognised.

##### Extension points

The code is organised as the library (the package trabecular: input and output, generation, micro-FE, DVC, alignment, validation, morphometrics, the quantum bridge and export), the pages of the web application, the command-line scripts that produce every result in this paper, and the tests. Three extension points are kept small. A similarity measure for comparing fields is a function of two sub-volumes registered in one dictionary of the library, which makes it selectable in the application; NCC is the default, and another measure can be added the same way. A dimension reduction is a function that takes the standardised features and returns the components with the information needed to transform new samples, added to the list of available reducers. A load case is a set of boundary conditions in the shared FE assembly layer, used by both solvers. Each addition is expected to come with a known-answer test, as the existing ones do.

#### Supplementary Note 1: verification of the micro-FE solvers

The two solvers do not give the same apparent modulus for the same volume, for two reasons. The voxel solver lets the loaded faces slide (frictionless ends), whereas the tetrahedral solver clamps them, which stiffens the model. And linear tetrahedra are stiffer than hexahedra: in models of human trabecular bone they overestimated the apparent modulus by more than 5%, and by most at low BV/TV (Fraterrigo et al., 2026). Each solver is checked against exact solutions for its own boundary conditions (Supplementary Table S2), and results are compared within one solver.

Supplementary Table S2 lists the known-answer checks run by the in-app self-check, which uses its own test material ($E = 10$ GPa, $\nu = 0.3$) rather than the default tissue modulus of 18 GPa; because the solvers are linear, the relative errors do not depend on this choice. A solid block in compression returns the material modulus exactly with the voxel solver (frictionless ends), and the tetrahedral solver returns a modulus 1.9% above it on a column with clamped ends, as expected from the end constraint. A column of two materials behaves as springs in series within 1.4%, and torsion of a solid column returns the shear modulus within 3%, slightly stiff because the ends are held flat. The default solver tolerance of $10^{-6}$ gave the same apparent modulus as $10^{-10}$ to seven significant figures while reducing the solve time by a factor of 1.4–1.9 (Supplementary Table S3). Removing bone that does not join the loaded faces removed 0.04–3.4% of bone voxels on generated volumes, most at low BV/TV.

Binning the mask twofold before meshing, as the benchmark and the case study do, makes the elements coarser and so changes the apparent modulus. This was measured on matched synthetic volumes of the perforated preset ($80^3$ voxels at 39 µm, BV/TV 0.20–0.41, Tb.Th 206–210 µm, two seeds per BV/TV). Twofold binning by majority vote leaves about 2.7 elements across a mean trabecula. It raised BV/TV by about 10% and the axial modulus by 11–18% on average against full resolution, the error growing with BV/TV (Supplementary Fig. S3), and it reduced the solve time by a factor of 6–13. Fourfold binning, with 1.3 elements across a trabecula, raised BV/TV by 26–29% and the modulus by 5–54% on average, but its errors were not consistent between seeds (−14% and +25% at BV/TV 0.20), and it is not used. The real vertebral cubes have thicker trabeculae (mean Tb.Th 226 µm), so twofold binning leaves them about 2.9 elements, still slightly below the three to four recommended by Bouxsein et al. (2010).

Binning biases the benchmark only if it affects real and synthetic cubes differently. To check this, 11 real cubes and their matches from the four closest generators were also solved at full resolution (scripts/benchmark_fullres.py). Full resolution lowered the axial modulus by 10.0% for real bone and by 15–16% for every generator. Measured against full resolution, the binned moduli are about 11% too high for real bone and 18–19% too high for synthetic bone. Binning therefore makes the synthetic bone look slightly closer to real bone in stiffness than it is: the perforated preset is 15% less stiff than real bone on binned masks and 20% less stiff at full resolution (standardised difference −1.25 and −1.70). The order of the generators is the same at both resolutions.

### Supplementary Note 2: morphometrics against BoneJ and segmentation

To check the morphometrics against the reference implementation, BRIDGE and BoneJ 7.2.2 (Doube et al., 2010; Domander, Felder and Doube, 2021) in Fiji (ImageJ 1.54p; Schindelin et al., 2012) were run on the same 14 binary masks at 39 µm (validation/bonej_comparison): the cubes with the lowest and highest BV/TV from each of the five vertebral specimens, two matched synthetic cubes of the perforated preset, and two phantoms of known geometry, parallel plates 6 voxels thick and rods of radius 3 voxels, both repeating every 16 voxels. BV/TV was identical. On the real cubes, Tb.Th differed from BoneJ by $-0.2 \pm 0.2\%$ (mean ± SD; $r = 0.999$) and Tb.Sp by $+0.5 \pm 0.1\%$ ($r = 1.000$), and both were exact on the phantoms (Supplementary Table S4; Fig. 2f–j). DA was $0.025 \pm 0.006$ higher than BoneJ ($+3.8 \pm 0.7\%$, $r = 0.998$), a small, nearly constant offset that does not change the ranking of samples, and agreed within 0.004 on the phantoms. Conn.D, computed from the Euler characteristic corrected for the faces of the volume (Methods), was identical to BoneJ on every cube (difference below 0.0001 $mm^{-3}$). SMI was not compared because BoneJ2 no longer provides it (Domander, Felder and Doube, 2021). The last column of Supplementary Table S4 shows why matching the definitions alone was not enough. An earlier version of BRIDGE, which used the same definitions but simpler algorithms, gave Tb.Th 7.9% and Tb.Sp 5.3% below BoneJ, DA 24% below and Conn.D $5.5 \pm 5.1\%$ above on the same masks. Three algorithms were then aligned with BoneJ: the local thickness, which now uses exact distance-transform radii and the surface correction of Dougherty and Kunzelmann (2007); the anisotropy, now computed with BoneJ's line casting and ellipsoid fit; and the connectivity density, now corrected for the trabeculae cut by the faces of the volume (Methods). Every result in this paper uses the corrected measures.

BoneJ was run with its default settings: Thickness for both Tb.Th and Tb.Sp, Connectivity on each mask as segmented, and Anisotropy with 2,000 directions, 10,000 lines per direction and a sampling increment of 1.73 voxels (BRIDGE uses 300 directions, up to 3,000 lines and the same increment). Running BoneJ's Purify before Connectivity changed Conn.D by 0.2% on a test cube, and repeating Anisotropy changed DA by about 0.003, because BoneJ casts its lines in random directions.

Two further checks concern the choices of Methods. The direct Tb.N, $1/(\text{Tb.Th} + \text{Tb.Sp})$, agreed on the 44 vertebral cubes with an explicit measurement of the distance between mid-axes, taken on the ridge of the distance transform, to within 2% on average ($r = 0.98$), whereas the plate-model value BV/TV / Tb.Th was 19% higher (scripts/tbn_check.py). Thresholding each scan as a whole instead of each cube on its own histogram changed BV/TV by 0.004 ± 0.023 (mean ± SD over the 44 cubes; at most 0.08) and Tb.Th by +0.9 ± 4.3% (at most 15%). Group means are therefore unaffected, but single cubes can change by as much as the spread between cubes, which matters when cubes are compared one by one rather than as a group. The cause is the variation of grey levels within and between scans that are not calibrated to mineral density; with calibrated scans, the single threshold for the whole study that the guidelines recommend (Bouxsein et al., 2010) would remove this source of variation.

#### Supplementary Note 3: generator calibration and benchmark

In the presets and the benchmark, $A = 1.2$ voxels and $\sigma_w = 12$ voxels: each point of the field moves by about one voxel, and the direction of this movement changes over two to three intertrabecular lengths at 39 µm, so the warp bends the walls over several trabeculae without changing their local thickness. BV/TV is matched by bisection on $w$, to a tolerance of 0.005 in at most 40 steps. Tb.Th is matched by bisection on $\sigma$ between 0.8 and 6 voxels, to a tolerance of ±10 µm in at most 8 steps. If the target Tb.Th cannot be reached, the generator returns the closest volume and reports that Tb.Th did not converge.

Calibration converged quickly within the reachable range. For the perforated preset at $64^3$ voxels, ten random targets (BV/TV 0.20–0.45, Tb.Th 170–250 µm) all converged in one to four Tb.Th steps, taking 1.0–3.4 s on two cores, with BV/TV within 0.007 of its target. The reachable Tb.Th grows with BV/TV: at $\sigma = 0.8$ and 6 voxels the mean Tb.Th was 116 and 201 µm at BV/TV 0.15, 133 and 307 µm at 0.25, 153 and 424 µm at 0.35, and 179 and 583 µm at 0.45, so thin trabeculae at high BV/TV (for example Tb.Th below about 180 µm at BV/TV 0.45) cannot be reached. This range covers the porcine vertebral cubes used here (BV/TV 0.41 and Tb.Th 226 µm on average) and human trabecular bone: in femoral heads, for example, BV/TV is 0.20 ± 0.07 in hip fracture and 0.29 ± 0.11 in hip osteoarthritis, with Tb.Th 130–180 µm (Tamimi et al., 2020).

The benchmark compares six versions of the generator: the perforated preset, the same preset calibrated after imaging, the matched preset, a version with $p = 0.3$, and two isotropic versions with one and three closing passes. The mean Tb.Th of the matched cubes was within 4 µm of the real cubes (226 µm) for every generator except the isotropic version with three closing passes (274 µm) and the Voronoi plates (214 µm), so the scores of these two also reflect a difference in thickness.

A stricter test than the mean |SMD| asks whether real and synthetic cubes can be told apart at all. In this classifier two-sample test (Lopez-Paz and Oquab, 2016), a logistic regression learns from the nine measures to label each cube as real or synthetic and is scored by cross-validation. All cubes of a specimen and their synthetic matches are kept in the same fold, so that the classifier cannot succeed by recognising a specimen. An accuracy near 0.5 means the two sets cannot be told apart, and 1.0 that they always can. The classifier separated every synthetic generator from real bone (accuracy 0.94–1.00). As a reference, the real cubes of every specimen were split at random into two halves, which were compared with each other in the same way. Over 500 splits the accuracy was 0.50 ± 0.07 (mean ± SD), so two separate sets of real cubes cannot be told apart. With the same splits, comparing the real cubes of one half with the synthetic matches of the other again gave 0.94–1.00 for every generator. The same halves also test the reference value of the benchmark, in which each real cube was paired with the most similar cube from another specimen (mean |SMD| 0.11). That pairing used only 25 different cubes as partners, so it is a favourable estimate: between two separate halves of the real cubes the mean |SMD| was $0.19 \pm 0.08$. The score of the perforated preset did not change ($1.48 \pm 0.06$), and it remained well above this reference (scripts/c2st_disjoint.py). No generator is therefore yet statistically indistinguishable from real bone. For the perforated preset no single measure decides this. BS/BV alone reached an accuracy of 0.91, the axial correlation length 0.81 and DA 0.74, and each of the other measures 0.59–0.68, yet the nine together separated the sets almost perfectly (0.99), and still did (0.98) with BS/BV, Tb.Sp and Tb.N left out. The separation therefore comes from many small, consistent differences rather than from one failure.

Tb.N is reported here as the inverse of the mid-axis spacing (Methods). With the plate-model definition, Tb.N follows directly from the two calibrated quantities, BV/TV and Tb.Th, so it matched real bone for nine of the eleven generators (|SMD| of 0.3 or less) and said little about them. With the direct definition it measures spacing, and is 9% higher than real for the perforated preset, in line with its smaller Tb.Sp. Changing the definition shifted the overall scores by up to 0.7 but left the first five places unchanged.

The largest remaining difference is surface density: BS/BV was about 12% higher than real for every version of the generator. Matched synthetic cubes were passed through simulated micro-CT, Gaussian smoothing and re-segmentation, as the real cubes had been. This reduced BS/BV from 15.9 to 14.5 $mm^{-1}$ (real 14.2) and moved Tb.Sp, Conn.D and SMI towards real values (Supplementary Table S6), while Tb.Th rose by about 11%. Most of the surface gap is therefore an effect of imaging and segmentation rather than of the generator, which argues for comparing synthetic and real bone after the same imaging chain.

Calibrating the generator on the thickness measured after imaging, so that Tb.Th would match after the imaging chain, did not help. In the full benchmark with micro-FE (44 cubes), this variant ranked sixth of eleven (mean |SMD| 3.72 against 1.48 for the perforated preset). The thinner underlying structure broke up under noise and smoothing into many small connections, so that connectivity density more than doubled (17.8 against 7.3 $mm^{-3}$), DA fell to 0.39 and axial stiffness fell 38% below real, while BS/BV was not reduced (16.2 $mm^{-1}$). The perforated preset therefore remains the default, and the imaging chain is best treated as part of the comparison rather than as a target for calibration.

The exponents that relate stiffness to BV/TV (Results) are indicative, because the BV/TV of the cubes spans only 0.35–0.46. The moduli were also computed on masks binned twofold (Methods), which makes them about 11% too high for real bone and 18–19% too high for synthetic bone, so the gap to real bone is slightly wider at full resolution (Supplementary Note 1).

#### Supplementary Note 4: DVC accuracy and precision

Each displacement is an average over its sub-volume, so the spatial resolution of the displacement field is about $b$; each strain is a difference between sub-volumes $2s$ apart, so it describes a region of about $b + 2s$. Sub-volumes overlap when $s < b$, and neighbouring measurements are then not independent. By default the spacing is half the sub-volume size ($s = b/2$, an overlap of 50%), which gives a continuous grid, although neighbouring sub-volumes then share half of their material and are not independent. Greater overlap makes the grid denser but does not improve the spatial resolution (International Digital Image Correlation Society, 2018).

Independent sub-volumes ($s = b$), as used for the precision study, give errors that are not correlated between neighbours. The sub-volume size is a compromise between spatial resolution and precision: it should span several autocorrelation lengths of the image texture, which the platform reports, and be large enough for the precision needed (Supplementary Table S9).

The DVC page has two modes. In the known-deformation test, a volume is deformed by a field the platform chooses and the DVC must recover it: a rigid translation of any sub-voxel or whole-voxel size; a uniform strain along one axis ($-1\%$ by default), centred on the middle of the volume so that the displacement is largest at the faces; a smooth random field, white noise filtered by a Gaussian of $\sigma = 8$ voxels in each component and scaled to a largest displacement of 2 voxels; or the displacement of a micro-FE compression at 2% applied strain, multiplied by five so that it spans several voxels. Deformation uses backward warping, $g(\mathbf{x}) = f(\mathbf{x} - \mathbf{u}(\mathbf{x}))$, so the displacement the DVC should find at a reference point $\mathbf{X}$ is the solution of $\mathbf{U}(\mathbf{X}) = \mathbf{u}(\mathbf{X} + \mathbf{U}(\mathbf{X}))$, equation (9) of the main text, which is solved by fixed-point iteration; a uniform strain $e$ then reads as $e/(1 - e)$ on the reference grid. In the two-scan mode, the user supplies a reference and a deformed scan, such as scans acquired before and under load. For full analyses, spam offers affine shape functions (Stamati et al., 2020) and a global DVC on tetrahedral meshes with mechanical regularisation (Mendoza et al., 2019).

The errors on the concrete scan (Supplementary Table S7) are lower than those on repeated scans of bone (Supplementary Table S9). At zero strain, the random error averaged over the six strain components was about 130 microstrain on concrete against 525 microstrain for bone at the same sub-volume size of 24 voxels. Two reasons account for this. The sub-volume is physically larger on concrete (2.3 mm against 0.94 mm), and the added noise is synthetic, independent and uniform, whereas repeated scans carry real reconstruction noise and artefacts. The concrete tests therefore give the error on real texture with controlled noise, and the zero-strain test below gives it on real repeated images.

To compare with an established open code, the same concrete images were analysed with the local DVC of spam (Stamati et al., 2020; version 0.9.1, spam.DIC.ldic with its default settings: affine sub-volume shape function, linear interpolation and no initial guess). spam used a grid of the same spacing (12 voxels), with sub-volumes of 25 voxels against 24 for BRIDGE (Supplementary Table S8). Both codes measured uniform strains well: 1% compression along z read $-0.988\%$ with BRIDGE and $-0.979\%$ with spam (expected $-0.990\%$), and 1% tension along x read 1.007% and 0.992% (expected 1.010%). For rigid sub-voxel shifts, the displacement error of spam was 1.5–5 times that of BRIDGE (RMSE 0.018 against 0.0045 voxel for a shift of 0.2 voxel, and 0.023 against 0.0043 voxel for a shift of (0.4, 1.3, $-2.2$) voxels). Run times were similar: 42–47 s for BRIDGE and 50–70 s for spam, each in one process. spam was run with its defaults and would improve with tuned settings, so the comparison shows that the DVC of BRIDGE performs at the level of an established open code on the same images, not that it is more accurate in general.

In a zero-strain test, two scans of the same specimen are acquired with no load or deformation applied between them. They differ only by a rigid motion and image noise, so the true strain is zero everywhere and any strain the DVC reports is measurement error (Dall'Ara, Barber and Viceconti, 2014). Following earlier work on the same scans (Tozzi et al., 2017), the systematic error was taken as the mean absolute value of the mean of the six strain components, and the random error as the mean of their standard deviations. Independent sub-volumes of 16, 24, 32 and 48 voxels (0.62–1.87 mm) were used on the central $256 \times 224 \times 224$ voxels of the VOI1 scans and $256 \times 152 \times 152$ voxels of the VOI4 scans (ten pairs, five specimens, 39 µm, contrast equalised). The rigid offsets between scans, 0.01–1.45 voxels, do not affect the strains. The grey-level autocorrelation of a scan measures the size of the features that the DVC can match: it equals 1 for a voxel with itself and falls as the distance between two voxels grows, so the distance at which it has fallen to $1/e$ is the typical size of a feature of the texture, and beyond the distance at which it reaches 0.10 two voxels are practically independent. Computed as in DVC Challenge 2.0 (Tong et al., 2026; scripts/autocorrelation_lengths.py), the autocorrelation of these scans fell to $1/e$ within 2.8–3.8 voxels (110–150 µm) and to 0.10 within 4.8–6.5 voxels (190–250 µm). The corresponding values were 3.2 and 5.1 voxels for the bone scan of Supplementary Note 6 and 3.3 and 5.8 voxels for the concrete scan. Even the smallest sub-volume therefore spans about three of these lengths and the largest about eight, so every sub-volume holds enough independent texture to be matched.

On the same repeated scans, Tozzi et al. (2017) reported random errors of up to 221 microstrain (global ShIRT-FE) and 274 microstrain (local DaVis-DC) for sub-volumes of 48 voxels, and up to 1,203 and 1,771 microstrain for 16 voxels. Their systematic errors were below 100 microstrain for the global approach and up to 350 microstrain for the local one. Their regions and processing differ in detail, so the comparison is approximate. Even so, the random errors of BRIDGE (81 and 1,510 microstrain at these sizes) are of the same order, and its systematic error is at the lower end. Dall'Ara, Barber and Viceconti (2014), with a global approach on bovine bone at 10 µm, found a precision of 202–394 microstrain at a nodal spacing of 50 voxels (0.5 mm). In voxels this is close to the largest sub-volume here (48 voxels, 81 microstrain), although images, specimens and methods differ. Their accuracy includes the random scatter, so only the precision can be compared.

The random error here fell roughly as the 2.7th power of the sub-volume size (1,510 to 81 microstrain for a threefold increase), more steeply than the powers of about 1.5 (global) and 1.7 (local) given by the largest errors of Tozzi et al. (2017). Independent matching of sub-volumes predicts this. The displacement error of a sub-volume falls as the inverse square root of its number of voxels, $b^{-3/2}$, and each strain divides a difference of displacements by the distance between sub-volumes, which grows as $b$, giving about $b^{-5/2}$. A global approach couples neighbouring elements and so depends less on the size of each one.

Spam's local DVC was run on the same ten pairs, regions, sub-volume sizes and grid (Supplementary Table S9; Fig. 5i,j; scripts/spam_zero_strain.py). The two codes share the local approach but differ in implementation (Methods): BRIDGE matches each sub-volume as a rigid translation on a cubic-spline interpolation after contrast equalisation, whereas spam refines an affine transformation on a linear interpolation. Following spam's usual workflow, a global rigid registration seeded every sub-volume, which spam then refined with its default affine shape function; strains were computed from the sub-volume displacements as for BRIDGE. The systematic errors of the two codes were the same within their spread between pairs (41–51 microstrain for BRIDGE, 47–56 for spam). The random error of spam was higher by 48% at 0.62 mm (mean of the ratios over pairs), 19% at 0.94 mm and 9% at 1.25 mm, and the same at 1.87 mm (81 microstrain for both). At 0.62 mm, 2.3% of the spam sub-volumes (up to 8.6% in one pair) did not converge, whereas every BRIDGE sub-volume returned a result. spam was faster, taking 5–15 s per pair and sub-volume size against 13–19 s for BRIDGE, each in one process. BRIDGE was therefore at least as precise as spam on these scans, most clearly for small sub-volumes; as spam was run with its default settings, tuned settings could narrow the gap.

#### Supplementary Note 5: quantum bridge

To keep the browser responsive, the browser version builds datasets of modest size: on a two-core computer, generating and measuring one sample of $64^3$ voxels takes about 6 s, most of it for the measurement of DA, so a dataset of twenty samples takes about two minutes and the page limits each group to 200 samples and volumes to $128^3$ voxels. Larger datasets are generated with the command-line script scripts/make_dataset.py, which writes one file per sample to a folder and can be resumed, and the same reduction and encoding functions are then applied from the library. Both routes share one code base, so results from the browser and from the scripts are consistent. The page links to the scripts for users with more computing power.

The same reduction applies to mechanical fields: cubes of an FE strain field or a DVC displacement field are treated as greyscale images. Combining morphological and mechanical features in one feature vector is a possible next step.

An end-to-end pipeline should also allow the reverse step, from reduced data back to an image, so that results obtained on reduced data (for example a deformed state predicted in the quantum domain) can be viewed and checked in the digital domain. For PCA the inverse is direct, $\hat{\mathbf{x}} = \mathbf{s} \odot (W\mathbf{z}) + \boldsymbol{\mu}$, exact up to the discarded components; for image features it returns a low-resolution volume whose error falls as components are added. For non-linear reductions such as UMAP the inverse is approximate, and BRIDGE offers two routes back: UMAP’s own inverse transform, and the nearest stored sample in the reduced space, whose identifier retrieves its original volume (compared below). Both are available on the Dimension reduction page (“Go back from reduced data to the sample”) and in the library (inverse_pca, reconstruction_curve, nearest_sample, apply_umap and inverse_umap).

Two groups of twelve synthetic cubes ($64^3$ voxels) were generated with low (0.20–0.28) and high (0.36–0.45) BV/TV and reduced by PCA on their morphometrics (Fig. 7a–e). The first two components separated the groups (cross-validated accuracy 1.00), four components explained 98% of the variance, and BV/TV, Tb.Th, BS/BV and SMI had the largest weights (loadings) on the first component, which therefore mainly describes how much bone a cube holds and how thick its trabeculae are. The first four components were encoded as rotation angles on four qubits. The quantum-kernel study (Florez et al., 2026) also reduced, scaled and encoded its features, but it used 43 texture features of a micro-CT slice and a ZZ feature map, on eight qubits (four for partial least squares). There, UMAP kept the quantum and classical accuracies closest for BV/TV: the quantum kernel was 0.032 more accurate in repeated cross-validation ($p = 0.177$) and 0.030 less accurate on ten independent datasets ($p = 0.123$), and neither difference was significant. With linear reductions it was 0.090–0.116 less accurate. The bridge therefore offers UMAP next to PCA and stores the reduction with the data. Downstream, the exported angles define the feature map of a quantum kernel: each sample is loaded by $R_Y$ rotations on four qubits, and the kernel entry for two samples is the overlap of their quantum states, estimated on a simulator or a device. A support vector machine trained on this kernel then predicts the BV/TV class. The output includes example loaders for Qiskit Machine Learning and PennyLane that build these circuits from the stored angles, so the same files serve a classical support vector machine and a quantum model.

To test the reductions at a larger scale, the demonstration was repeated with the scripts on 100 samples per group ($64^3$ voxels; about 20 min to generate and measure on two cores, mostly the line-casting DA). Both morphometric and image features were used (each cube resampled to $12^3 = 1{,}728$ values), reduced to two components by PCA and by UMAP (Fig. 7f). Separation of the groups was scored by the five-fold cross-validated accuracy of a logistic regression on the two components and by the mean silhouette coefficient (Rousseeuw, 1987). On morphometrics both reductions separated the groups perfectly: two principal components explained 90% of the variance, and UMAP gave tighter clusters (silhouette 0.85 against 0.52). On image features, PCA still separated the groups (accuracy 1.00, silhouette 0.67), although two components explained only 5.5% of the variance, because the first component follows the bone fraction. UMAP separated them poorly (accuracy 0.615, silhouette 0.06). UMAP builds its embedding from the nearest-neighbour graph of the data (McInnes, Healy and Melville, 2018). In the raw voxel values of independent random microstructures, the nearest neighbours of a sample are set mostly by the random placement of trabeculae rather than by the group, and so is the embedding. The result is therefore specific to raw image features. It does not conflict with the quantum-kernel study, in which UMAP performed best, because there it was applied to texture features computed from the images and not to raw voxel values. Ten samples per group, the size used in the browser, gave the same results on morphometrics and with PCA. Each reduction took under 0.3 s once compiled, so generating the dataset, not reducing it, sets the run time.

Because UMAP was the reduction with which a quantum kernel matched its classical counterpart, its fitness for the bridge was tested on the morphometric features of the same 200 samples (scripts/umap_analysis.py; Supplementary Fig. S8). Over ten random seeds, UMAP separated the groups perfectly every time, with tighter clusters than PCA (silhouette 0.78–0.88 against 0.52), slightly better preservation of neighbourhoods (trustworthiness, Kaski et al., 2003, 0.98 against 0.97) and embeddings of nearly the same shape (Procrustes disparity 0.01–0.14). Held-out samples placed with the saved model were classified correctly. Returning from two UMAP components to the features through the nearest stored sample gave a mean error of 0.27 standard deviations per feature (BV/TV within 0.017 and Tb.Th within 6 µm on average), close to the exact inverse of PCA (0.20), whereas UMAP’s own inverse transform gave 0.47 (Supplementary Fig. S8b); the nearest stored sample is therefore the way back from UMAP (Methods). UMAP’s own inverse is reliable only for points inside the region covered by the training samples, and the software warns when a point lies outside it. For the angle encoding of the bridge, the typical similarity between different samples fell as qubits were added, from 0.64 to 0.33 for PCA and from 0.48 to 0.31 for UMAP between two and eight qubits. This is the onset of the concentration described by Thanasilp et al. (2024). The UMAP kernel also had more contrast between groups (spread 0.46 against 0.27 at two qubits). On these two well-separated groups every kernel classified perfectly, so the test shows the mechanism rather than the accuracy loss found in the quantum-kernel study, which used harder data.

For mechanical data, the von Mises strain field of a $96 \times 96 \times 64$ perforated volume under 1% compression (apparent modulus of 3.2 GPa) was cut into 144 cubes of $16^3$ voxels and reduced the same way (Fig. 7g). Two principal components explained 15% of the variance, and the first was correlated with the bone fraction of the cube ($|r| = 0.67$), so the reduced strain maps keep the main link between local density and load sharing. Going back from reduced image features to images (Fig. 7h,i) showed the limit of a linear reduction of random microstructures. The relative reconstruction error was 97% with two components, 91% with 16 and 71% with 64, so a few components recover the bone fraction of a cube but not the position of its trabeculae. Recovering detail will need either more components or a learned, non-linear decoder, which bears directly on how much information a few qubits can carry.

#### Supplementary Note 6: case studies

The main text reports micro-FE driven by the measured displacement in the most deformed of the five loaded vertebrae. In the other four (68,581–77,919 elements), the RMS differences between micro-FE and DVC displacement were of the same size (0.6–2.2 µm), but the axial displacement varied by only 5–10 µm across the box (0.14–0.25 voxel), so these differences were a large part of the signal and the correlations fell to 0.40–0.92 (Fig. 6i). Under the same load, the centre of these four vertebral bodies deformed too little for a closer comparison. The close agreement in displacement once the boundary conditions are replicated matches earlier validation studies of micro-FE against DVC (Zauel et al., 2006; Chen et al., 2017; Costa et al., 2017), and the weaker agreement in local strain matches Zauel et al. (2006). In this dataset, the published micro-FE agreed with the BoneDVC displacements in the central region of the five intact vertebrae with $R^2$ between 0.69 and 0.99, depending on specimen and direction (Palanca, Oliviero and Dall'Ara, 2022).

Together, the two case studies show what each kind of test can establish. The synthetic match was 15% softer than the real region although BV/TV, Tb.Th and DA agreed, mainly because it had fewer connections, which confirms the benchmark finding that matching density, thickness and fabric does not fix stiffness. A known deformation imposed on a repeated scan gives an exact answer and so measures the error of the DVC, but only for a deformation that the model already predicts. The loaded scans test the whole chain against a real deformation, with BoneDVC as an independent reference, and show that BRIDGE, spam and BoneDVC agree in displacement to a few micrometres, and that micro-FE driven by the measured boundary displacements reproduces the displacement inside the bone.

#### Supplementary Note 7: run time and memory

Supplementary Table S11 gives the time of each step of the case study, from DICOM to encoded data, and Supplementary Table S12 the time of the main steps against volume size (Supplementary Fig. S4). Both were measured on two machines: the two-core cloud computer with 7 GB of memory on which most results in this paper were computed, and a laptop (Intel Core i7-13700H, 14 cores, 32 GB, Windows). The two machines gave identical results. The whole case study took 172 s on the cloud computer, where micro-FE was the largest step (36%), and 231 s on the laptop, where the main steps took 14–24% each. The laptop was faster for micro-FE, whose solver uses several cores, but slower for the steps that run on one core, which are sensitive to the power settings and background load of a laptop. Repeat runs on the laptop in the same environment took up to 265 s for the case study and up to 37% longer for single steps, so laptop times are typical rather than exact. Generation, morphometrics and DVC scale roughly with the number of voxels: a $192^3$ volume (7 million voxels) was generated in 11–17 s and correlated in 37–91 s. Morphometrics take about 5 s for a $96^3$ cube, most of it the line-casting DA.

Full-resolution micro-FE is limited by memory rather than time. A $128^3$ volume (about 0.7 million bone voxels, 2 million unknowns) exceeded the 7 GB of the cloud computer but was solved on the laptop in 212–370 s with a peak of 13 GB. A $192^3$ volume (2.5 million elements) took 21–32 min with a peak of 25 GB of the 32 GB available. The tetrahedral solver, with six elements per bone voxel, needed about two-thirds of the memory of the voxel solver but was slower (376 s and 8 GB at $128^3$). Larger volumes are therefore binned, as in the case studies, or run on a workstation or cluster.

### Supplementary Tables

**Supplementary Table S1** Parameters of the generator (trabecular.fe.coupling.generate_bone_volume and its calibrated version). Defaults are those of the library; the app's free sliders start from other values (warp 2.0 and 10, closing 1, minimum component 200), and the matched and perforated presets set $a = 2$, one closing pass, $A = 1.2$, $\sigma_w = 12$ and, for the perforated preset, $p = 0.15$, $c = 2$ and $s = 0.8$.

| Parameter (code name) | Symbol | Default | Range in the app | Effect |
| --- | --- | --- | --- | --- |
| Target BV/TV (target_bvtv) | BV/TV | 0.33 | 0.05–0.50 | Volume fraction matched by bisection on w |
| Target Tb.Th (target_tbth_um) | Tb.Th | none (optional) | 80–300 µm | Mean local thickness matched by bisection on $\sigma$ |
| Field scale (base_sigma) | $\sigma$ | 2.5 voxels | 1.0–6.0 | Larger $\sigma$: thicker, more widely spaced walls |
| Anisotropy ratio (aniso_ratio) | a | 1.0 | 0.5–3.0 | Stretches the field along $z$; $a = 2$ in both presets |
| Warp amplitude (warp_amp) | A | 1.2 voxels | 0–3 | Size of the random displacement that bends the walls |
| Warp correlation length (warp_sigma) | $\sigma$w | 12 voxels | 3–25 | Length over which the warp varies |
| Wall half-width (set by calibration) | w | – | – | Width of the zero-crossing band; sets BV/TV |
| Closing passes (close_iters) | – | 3 | 0–6 | Morphological closing; one pass in the presets; more passes thicken the thinnest walls |
| Minimum component (min_component) | – | 400 voxels | 0–1,000 | Removes floating pieces of bone |
| Surface smoothing (smoothing) | s | 0.35 voxel | 0.35–1.5 | Gaussian rounding of the surface; 0.8 in the perforated preset |
| Perforation (perforation) | p | 0 | 0–0.4 | Fraction of the volume kept free of bone by the second field |
| Perforation scale (perforation_scale) | c | 2 | fixed | How much coarser the perforation field is than the first |
| Random seed (seed) | – | 100 | any integer | Reproduces a structure exactly |
| Voxel size (voxel_um) | – | 39 µm | any | Converts voxel lengths to micrometres |
| Bone / marrow intensity (bone_mean, marrow_mean) | – | 90 / 15 | 50–200 / 5–50 | Synthetic greyscale only |
| Fill smoothing (solid_fill_sigma) | – | 0.8 voxel | 0.2–2.0 | Synthetic greyscale only: blur of the bone fill |
| Noise and texture SD (noise_sd, bg_tex_sd) | – | 2.0 / 0.5 | 0–10 / 0–5 | Synthetic greyscale only |

**Supplementary Table S2** Known-answer checks (in-app self-check; E = 10 GPa, $\nu$ = 0.3, 39 µm voxels)

| Check | Expected | Obtained | Result |
|---|---|---|---|
| Voxel FE, solid block, compression | 10,000 MPa | 10,000.0 MPa | pass |
| Voxel FE, two materials in series | 7,111 MPa | 7,208 MPa (+1.4%) | pass |
| Voxel FE, torsion of solid column | G = 3,846 MPa, ratio 1.00–1.05 | 3,962 MPa (ratio 1.030) | pass |
| Tetrahedral FE, solid column | 10,000–10,500 MPa; $\varepsilon_{zz} = -0.010$ | 10,187 MPa; $\varepsilon_{zz} = -0.010000$ | pass |
| DVC, translation (0.4, 1.3, −2.2) voxels | < 0.05 voxel | 0.020 voxel | pass |
| DVC, uniform strain −1% | −0.990% | −0.988% | pass |
| Local thickness of a 6-voxel plate | 6.00 voxels | 6.00 voxels | pass |
| Generator BV/TV target 0.30 | 0.300 ± 0.010 | 0.304 | pass |

**Supplementary Table S3** Effect of the solver tolerance (96 × 96 × 40 generated volume, BV/TV 0.33, two-core computer)

| Solver (unknowns) | Tolerance | Iterations | Time (s) | Apparent modulus (MPa) |
|---|---|---|---|---|
| Voxel (541,185) | $10^{-10}$ | 110 | 82.0 | 1491.1783 |
| Voxel (541,185) | $10^{-6}$ | 43 | 44.0 | 1491.1784 |
| Tetrahedral (530,265) | $10^{-10}$ | 74 | 52.2 | 1887.5095 |
| Tetrahedral (530,265) | $10^{-6}$ | 37 | 36.3 | 1887.5091 |

**Supplementary Table S4** Agreement of BRIDGE with BoneJ on the same masks (10 real vertebral cubes and two phantoms, 39 µm)

| Measure | Real cubes: BRIDGE – BoneJ (mean ± SD) | r | Plates phantom: BRIDGE / BoneJ | Rods phantom: BRIDGE / BoneJ | Real cubes, earlier version of BRIDGE |
|---|---|---|---|---|---|
| BV/TV | 0.0 ± 0.0% | 1.000 | 0.375 / 0.375 | 0.113 / 0.113 | 0.0% |
| Tb.Th (µm) | −0.2 ± 0.2% | 0.999 | 234.0 / 234.0 | 246.7 / 246.7 | −7.9 ± 0.9% |
| Tb.Sp (µm) | +0.5 ± 0.1% | 1.000 | 390.0 / 390.0 | 652.4 / 650.1 | −5.3 ± 0.5% |
| Conn.D ($mm^{-3}$) | 0.0 ± 0.0% | 1.000 | – | – | +5.5 ± 5.1% |
| DA | +0.025 ± 0.006 (+3.8%) | 0.998 | 1.000 / 0.998 | 0.990 / 0.994 | −0.157 ± 0.017 (−24%) |

*The two matched synthetic cubes agreed similarly (Tb.Th −1.0%, Tb.Sp +0.8%, Conn.D identical, DA +0.018). Conn.D was not compared on the phantoms. Last column: an earlier version of BRIDGE with the same definitions but simpler algorithms, before three algorithms were aligned with BoneJ (Supplementary Note 2).*

**Supplementary Table S5** Architecture and stiffness of matched synthetic bone against real vertebral bone (means over 44 cubes; SMD in brackets).

| Measure | Real | Matched preset | Perforated preset | Perforation 0.3 |
|---|---|---|---|---|
| Tb.Sp (µm) | 441 | 375 (−2.09) | 389 (−1.67) | 387 (−1.71) |
| Tb.N ($mm^{-1}$) | 1.50 | 1.68 (+2.26) | 1.64 (+1.76) | 1.65 (+1.89) |
| BS/BV ($mm^{-1}$) | 14.2 | 15.9 (+3.79) | 15.9 (+3.70) | 16.1 (+4.06) |
| Conn.D ($mm^{-3}$) | 7.30 | 2.68 (−4.78) | 6.31 (−1.03) | 9.63 (+2.40) |
| SMI† | −1.23 | −1.52 (−0.71) | −1.47 (−0.58) | −1.51 (−0.68) |
| DA | 0.660 | 0.657 (−0.05) | 0.603 (−0.85) | 0.531 (−1.95) |
| Corr. length xy (µm) | 113 | 104 (−1.69) | 108 (−0.98) | 112 (−0.31) |
| Corr. length z (µm) | 236 | 202 (−1.30) | 197 (−1.50) | 191 (−1.71) |
| Axial modulus / E | 0.317 | 0.301 (−0.38) | 0.273 (−1.04) | 0.242 (−1.75) |
| Transverse modulus / E | 0.168 | 0.154 (−0.40) | 0.142 (−0.75) | 0.126 (−1.22) |
| Axial / transverse modulus | 1.93 | 1.99 (+0.28) | 1.96 (+0.15) | 1.97 (+0.19) |
| Mean $\lvert SMD \rvert$ (nine measures) | 0.11* | 1.86 | 1.48 | 1.89 |

** Real cube against the most similar cube from another specimen. † Reported for comparison with earlier studies; not scored (Methods).*

**Supplementary Table S6** Effect of the imaging chain on matched synthetic cubes (perforated preset, 11 cubes; SMD in brackets). Generated: the binary volume from the generator, measured directly; after imaging and segmentation: the same volume converted to a simulated micro-CT image, smoothed and re-segmented as the real cubes were

| Measure | Generated | After imaging and segmentation | Real |
|---|---|---|---|
| Tb.Th (µm) | 224 (−0.42) | 249 (+3.93) | 227 |
| Tb.Sp (µm) | 395 (−1.58) | 424 (−0.64) | 444 |
| BS/BV ($mm^{-1}$) | 15.9 (+3.89) | 14.5 (+0.58) | 14.2 |
| Conn.D ($mm^{-3}$) | 6.09 (−1.19) | 7.83 (+0.63) | 7.23 |
| SMI† | −1.45 (−0.61) | −1.12 (+0.21) | −1.21 |

*† Reported for comparison only; not scored (Methods).*

**Supplementary Table S7** DVC errors on the concrete scan (RMSE, root-mean-square error; SD, standard deviation of the loaded strain component, $\varepsilon_{zz}$, or $\varepsilon_{xx}$ for tension; $µ\varepsilon$, microstrain; sub-volumes of 24 voxels, spacing 12, 2% noise, contrast equalised unless stated).

| Applied deformation | Displacement RMSE (voxel) | Strain measured / expected | Strain SD ($µ\varepsilon$) |
| --- | --- | --- | --- |
| Rigid shift 0–0.5 voxel (with refinement) | 0.004 | – | – |
| Rigid shift 0.5 voxel (phase correlation only) | 0.161 (bias −0.158) | – | – |
| Rigid shift (0.4, 1.3, −2.2) voxel | 0.004 | 0.000 / 0 | 147 |
| Compression 0.5% (z) | 0.007 | −0.498% / −0.498% | 283 |
| Compression 1% (z) | 0.011 | −0.988% / −0.990% | 477 |
| Compression 2% (z) | 0.020 | −1.956% / −1.961% | 955 |
| Tension 1% (x) | 0.013 | 1.006% / 1.010% | 542 |
| Tension 1% (x), no equalisation | 0.015 | 1.044% / 1.010% | 602 |
| Smooth random field, max 2 voxels | 0.066 | – | ~2,050 |

**Supplementary Table S8** BRIDGE and spam on the same concrete images with a known applied deformation (97 µm voxels, 2% noise; sub-volumes of 24 and 25 voxels on a 12-voxel grid; spam with default settings; scored on the 1,164 and 1,140 sub-volumes inside the concrete)

| Applied deformation | Displacement RMSE (voxel), BRIDGE / spam | Expected strain (%) | Measured strain (%), BRIDGE / spam | Time (s), BRIDGE / spam |
| --- | --- | --- | --- | --- |
| Rigid shift 0.2 voxel along x | 0.0045 / 0.018 | 0* | – | 43 / 50 |
| Rigid shift 0.5 voxel along x | 0.0045 / 0.0069 | 0* | – | 45 / 55 |
| Rigid shift (0.4, 1.3, −2.2) voxel | 0.0043 / 0.023 | 0* | – | 47 / 70 |
| Compression 1% along z | 0.011 / 0.012 | −0.990† | −0.988 / −0.979 | 44 / 54 |
| Tension 1% along x | 0.012 / 0.012 | 1.010† | 1.007 / 0.992 | 42 / 56 |

* Rigid shifts change position but not shape; they test displacement only.

† Strain relative to the deformed image, $e/(1-e)$ for an applied strain $e$ (negative in compression).

Separate run from Supplementary Table S7 with new noise, so the BRIDGE values differ slightly (tension 1.007% against 1.006%).

**Supplementary Table S9** DVC errors on repeated scans of vertebral bone, BRIDGE and spam on the same images (ten pairs; mean ± SD over pairs)

| Sub-volume (voxels) | Size (mm) | Sub-volumes per pair | Systematic error ($µ\varepsilon$), BRIDGE / spam | Random error ($µ\varepsilon$), BRIDGE / spam |
| --- | --- | --- | --- | --- |
| 16 | 0.62 | 1,215–2,535 | 41 ± 18 / 48 ± 27 | 1,510 ± 378 / 2,271 ± 699 |
| 24 | 0.94 | 360–810 | 41 ± 20 / 49 ± 29 | 525 ± 128 / 626 ± 170 |
| 32 | 1.25 | 112–252 | 46 ± 21 / 47 ± 21 | 241 ± 60 / 262 ± 67 |
| 48 | 1.87 | 45–80 | 51 ± 27 / 56 ± 29 | 81 ± 20 / 81 ± 20 |

*spam 0.9.1: global rigid registration, then spam.DIC.ldic with its default settings (affine shape function, linear interpolation), sub-volumes (spam’s ‘windows’) of* $2\,\mathrm{hws}+1$ *voxels with hws half the sub-volume size; strains from the sub-volume displacements as for BRIDGE; converged sub-volumes only.*

**Supplementary Table S10** Case study: real vertebral bone and its matched synthetic volume (Specimen 1, VOI4, 192 × 96 × 96 voxels)

| Measure | Real | Synthetic (perforated preset) | Difference |
| --- | --- | --- | --- |
| BV/TV | 0.410 | 0.413 | +1% |
| Tb.Th (µm) | 241 | 247 | +2% |
| Tb.Sp (µm) | 482 | 421 | −13% |
| Tb.N ($mm^{-1}$) | 1.38 | 1.50 | +8% |
| Conn.D ($mm^{-3}$) | 5.82 | 3.42 | −41% |
| SMI† | −1.19 | −1.47 | −0.29 |
| DA | 0.656 | 0.643 | −2% |
| Apparent modulus, axial (GPa) | 5.44 | 4.62 | −15% |

*† Reported for comparison only; not scored (Methods).*

**Supplementary Table S11** End-to-end run time of the case study on a two-core cloud computer (7 GB memory) and a laptop (Intel Core i7-13700H, 14 cores, 32 GB, Windows)

| Step | Cloud (s) | Share | Laptop (s) | Share |
|---|---|---|---|---|
| Load DICOM pair and segment | 0.3 | <1% | 2.4 | 1% |
| Morphometrics of the real bone | 27.4 | 16% | 45.0 | 19% |
| Generate matched synthetic volume | 36.6 | 21% | 54.7 | 24% |
| Micro-FE, real and synthetic (binned twofold) | 61.6 | 36% | 45.5 | 20% |
| Apply FE deformation to the second scan | 0.7 | <1% | 1.6 | 1% |
| DVC and comparison with FE | 16.8 | 10% | 31.6 | 14% |
| Quantum bridge (128 cubes: morphometrics, PCA, encoding, output files) | 28.3 | 16% | 50.3 | 22% |
| Total | 171.7 | 100% | 231.0 | 100% |

*Laptop: first of three runs in the same environment; the repeats took 255 s (micro-FE 50.7 s, DVC 47.0 s, quantum bridge 57.3 s) and 265 s in total.*

**Supplementary Table S12** Run time (s) against volume size on the cloud computer / laptop of Supplementary Table S11 (perforated preset, BV/TV 0.35; DVC sub-volume 32, step 16; tetrahedral solver and peak memory on the laptop only)

| Volume | Voxels | Generate | Morphometrics | Micro-FE, voxel | Micro-FE, tetrahedral | Peak memory, voxel / tetrahedral FE (GB) | DVC |
|---|---|---|---|---|---|---|---|
| $64^3$ | 0.26 M | 0.5 / 1.0 | 3.6 / 8.0 | 64 / 65 | – / 41 | 1.0 / 0.8 | 0.3 / 0.8 |
| $96^3$ | 0.88 M | 1.0 / 2.7 | 13.7 / 25.1 | 125 / 138 | – / 139 | 5.4 / 3.5 | 2.4 / 5.5 |
| $128^3$ | 2.1 M | 3.0 / 7.6 | 34.9 / 71.8 | out of memory / 270 | – / 376 | 13.1 / 8.2 | 7.6 / 16.0 |
| $192^3$ | 7.1 M | 10.8 / 16.8 | 118.4 / 192.7 | – / 1,258 | not run | 24.8 / – | 36.9 / 91.2 |

*Laptop micro-FE varied between runs: 50–88 s at $64^3$, 89–149 s at $96^3$, 212–370 s at $128^3$ and 1,258–1,899 s at $192^3$; other steps varied by −18% to +29%. Peak memory is the largest resident memory of the Python process during the step.*

### Supplementary Figures

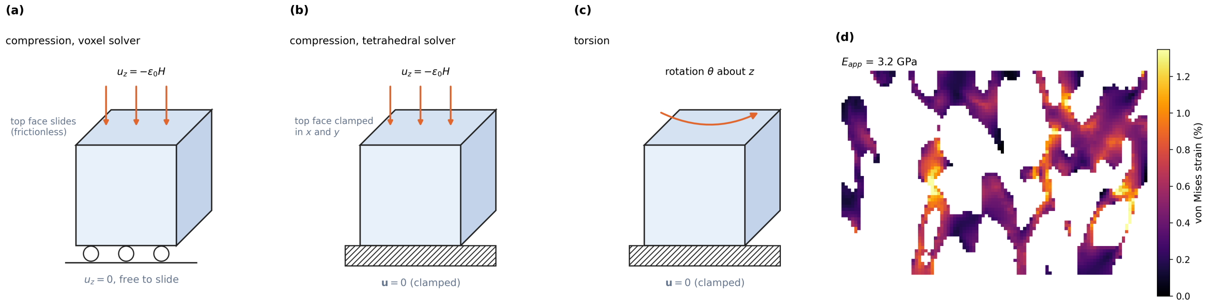


**Supplementary Fig. S1** Boundary conditions of the micro-FE solvers and an example solution. (a) Compression with the voxel solver: the loaded faces slide freely; (b) compression with the tetrahedral solver: clamped faces; (c) torsion about the loading axis; (d) example of von Mises strain on an axial slice of a generated volume (perforated preset, BV/TV 0.35, 96 × 96 × 64 voxels at 39 µm; apparent modulus 3.2 GPa) under 1% compression with the voxel solver.

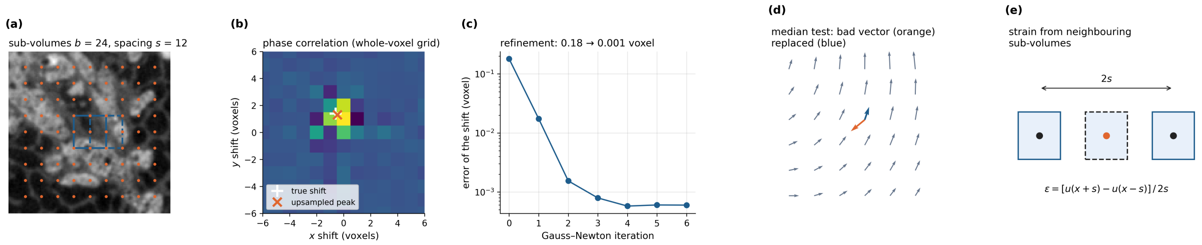


**Supplementary Fig. S2** The DVC method on a vertebral scan (39 µm). (a) Sub-volumes of side $b$ on a grid of spacing $s$; (b) phase correlation of one sub-volume with a copy shifted by (1.4, −0.6) voxels, whose upsampled peak gives a first estimate of the shift, still biased towards whole and half voxels; (c) Gauss–Newton refinement from that peak, which reduces the error of the shift from 0.18 to below 0.001 voxel in three iterations; (d) the normalised median test replacing a vector that disagrees with its neighbours (orange) by the median of its neighbours (blue); (e) strain from the displacements of neighbouring sub-volumes.

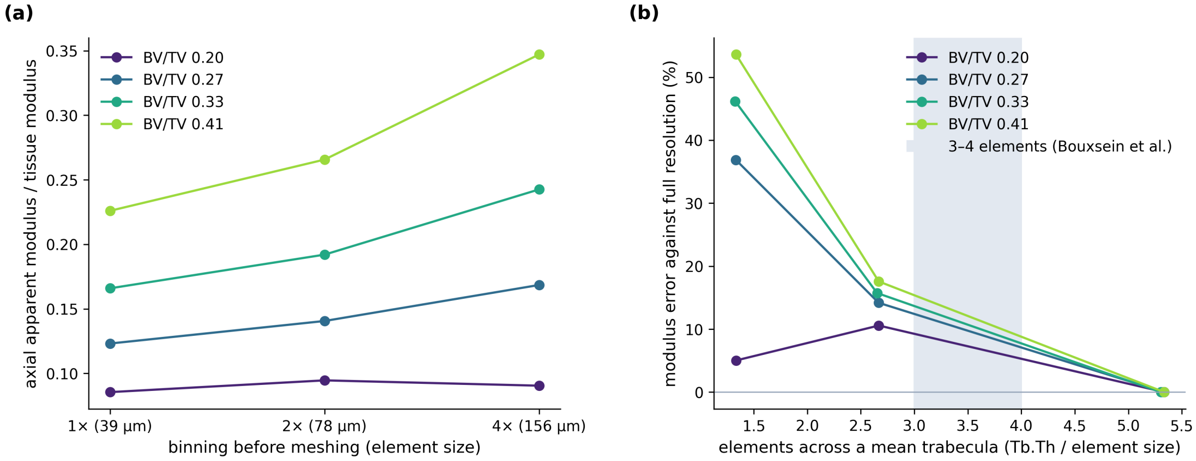


**Supplementary Fig. S3** Effect of mesh resolution on micro-FE: (a) axial apparent modulus and (b) its error against full resolution, for matched synthetic volumes of the perforated preset ($80^3$ voxels at 39 µm, Tb.Th about 210 µm) binned one-, two- and fourfold before meshing, at four BV/TV values (mean of two seeds; one seed at 0.41). The shaded band marks the three to four elements across a trabecula recommended by Bouxsein et al. (2010).

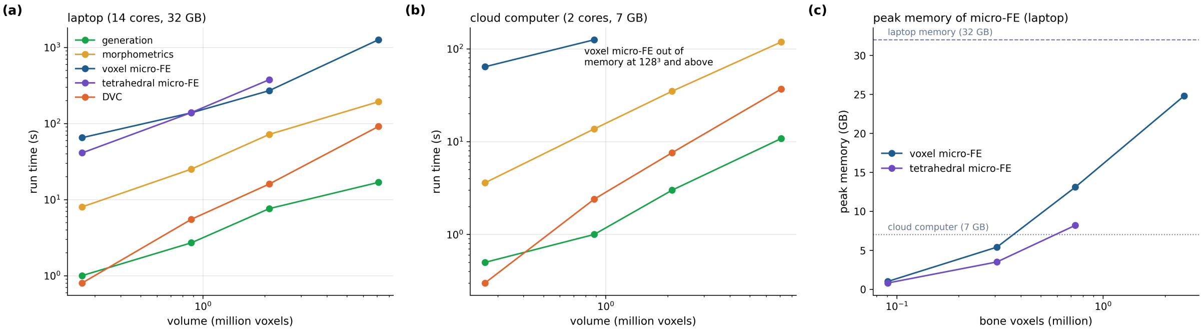


**Supplementary Fig. S4** Run time and memory against volume size (data of Supplementary Table S12; perforated preset, BV/TV 0.35). (a) Laptop and (b) two-core cloud computer: run time of each step; (c) peak memory of voxel and tetrahedral micro-FE on the laptop against the number of bone voxels, with the memory of each machine.

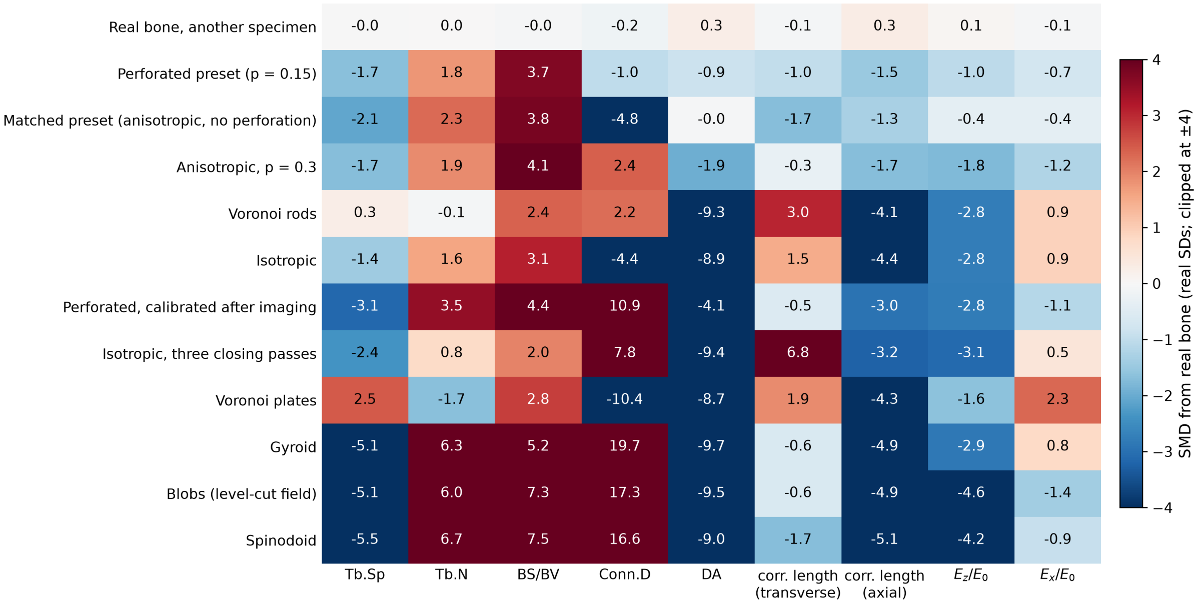


**Supplementary Fig. S5** Standardised mean difference (SMD) from real bone for every generator and each of the nine scored measures (44 cubes of 3.7 mm, 39 µm, five specimens; colour scale clipped at ±4 SD). Rows are ordered by mean |SMD|; the top row compares real cubes with the most similar cube of another specimen.

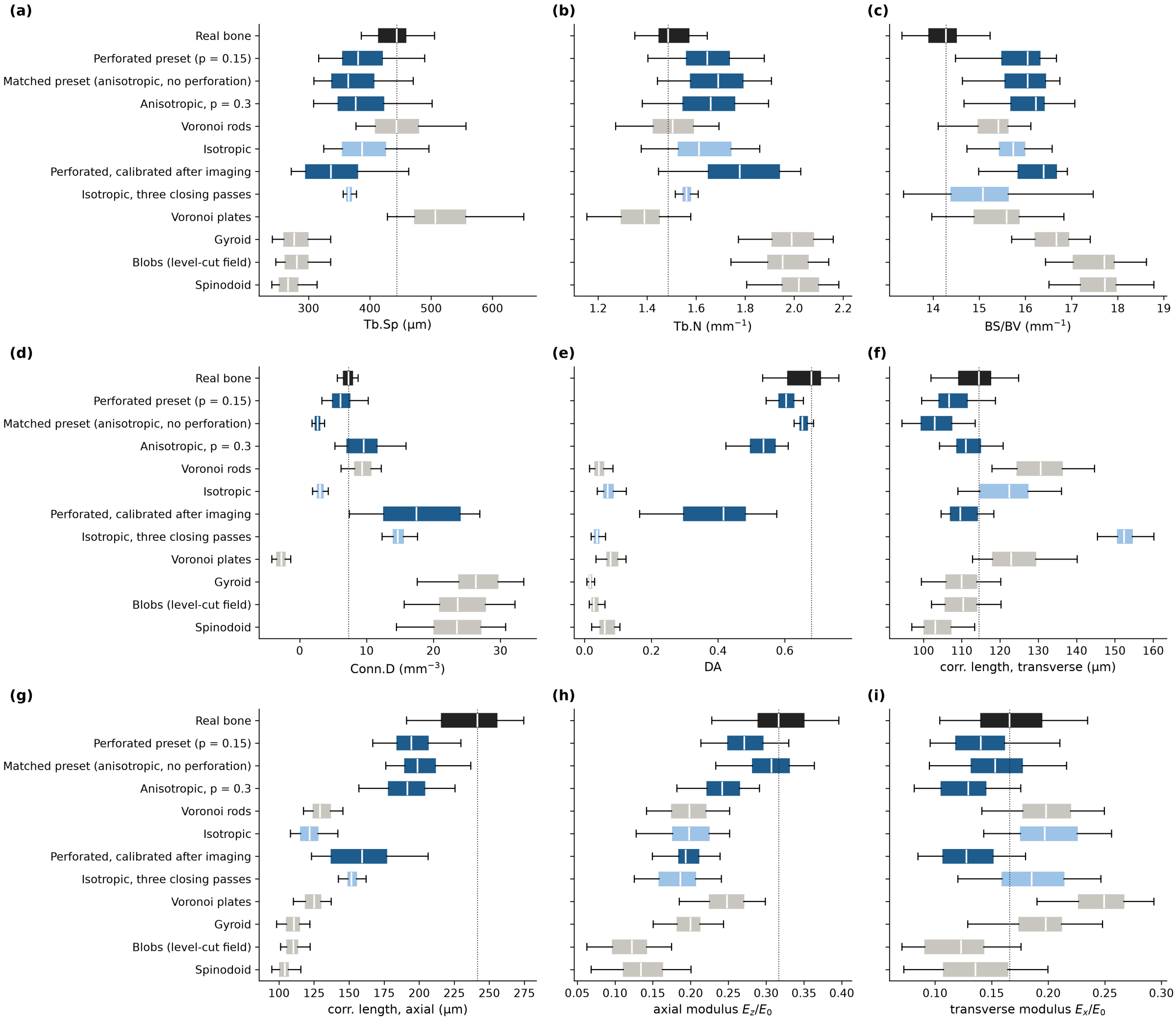


**Supplementary Fig. S6** Distribution of each scored measure over the 44 matched cubes for real bone and every generator: (a) Tb.Sp, (b) Tb.N, (c) BS/BV, (d) Conn.D, (e) DA, (f) transverse and (g) axial correlation length, (h) axial and (i) transverse apparent modulus relative to the tissue modulus (micro-FE on masks binned twofold). Boxes show the median and interquartile range, whiskers extend to 1.5 times the interquartile range, and the dotted line marks the median of real bone. Colours as in Fig. 4.

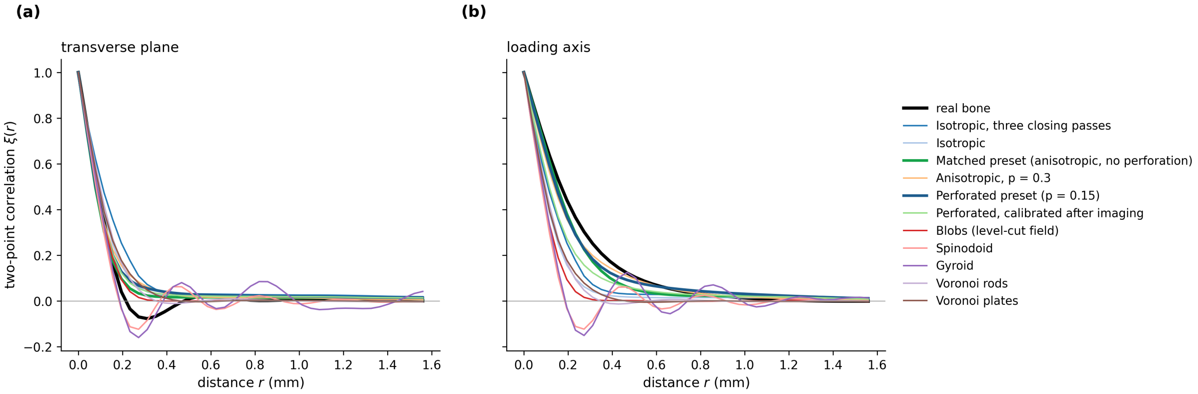


**Supplementary Fig. S7** Two-point correlation of the bone phase in the transverse plane and along the loading axis, real bone and every generator.

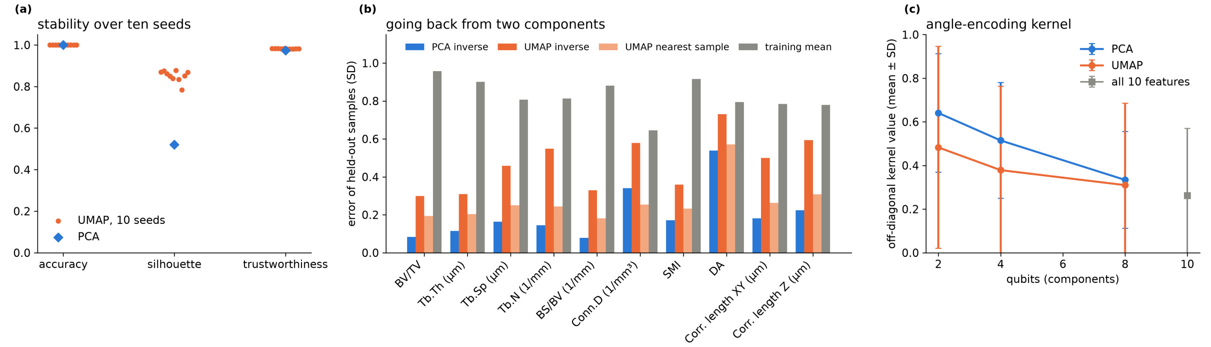



**Supplementary Fig. S8** UMAP in the quantum bridge (200 synthetic samples, morphometric features). (a) Group separation, silhouette and trustworthiness for UMAP over ten random seeds and for PCA; (b) error of recovering the features of held-out samples from two components, in standard deviations of each feature; (c) mean ± SD of the off-diagonal entries of the angle-encoding kernel against the number of qubits.
